# Collateral sensitivity associated with adaptive resistance to killer yeast toxin

**DOI:** 10.64898/2026.12.09.772713

**Authors:** EmilyClare Baker, Angelina Chan, Isabella Castellano-Moen, Katja Schwartz, Magdalena Pieczynska, J. Arjan G.M. de Visser, Gavin Sherlock, Michelle Hays

## Abstract

Some yeasts are killers; they secrete toxins that kill neighboring cells while protecting themselves with an intracellular antidote. Killers have an advantage in heterogeneous populations containing sensitive cells, where they can outcompete sensitive lineages, although toxin production comes at a metabolic cost. Sensitive cells may become resistant to killer toxin through mutation. However, while genetic screens have identified loss of function mutations that can lead to toxin resistance, gain of function mutations that provide protection against killer toxin, and might be selected during experimental evolution, have not been characterized.

Here we identify a toxin-resistance mutation that arose in a sensitive strain during a coevolution experiment with killer yeast. Killer strains secrete a protein toxin into their environment that kill neighboring competitors, while protecting themselves with an intracellular antidote. Through bulk segregant analysis, we identified a putative gain-of-function missense mutation in the HOG osmoregulatory pathway component *SSK1*. This dominant-acting missense mutation is sufficient to protect yeasts from the K1 toxin but comes with collateral sensitivity tradeoffs to other antifungal treatments. *SSK1* is a member of a two-component system, which is not found in metazoans, and has been implicated in fungal adaptation and pathogenesis. Our study further supports the potential of two-component systems, and Ssk1 in particular, as antifungal drug targets.

Understanding how fungi adapt, attack and defend themselves in natural and laboratory conditions has important implications for global health and biotechnology, ranging from fungal pathogen emergence and the spread of drug resistance, to being sources of novel natural products and biotechnology tools themselves.

## Introduction

Killer yeast produce secreted toxins that kill competing cells in their environment^1–3^. These broadly acting toxins can kill other yeasts, filamentous fungi, and even some bacterial species^4^. Notably, in *Saccharomyces cerevisiae,* these toxin production systems are often encoded by dsRNA viruses^3^. A viral satellite, M, encodes a toxin-antitoxin system where the antitoxin component remains within the host cell, while the protein killing factor is released into the environment^1^. M imposes a metabolic cost on its host cell while conferring a context-specific benefit when the host competes with sensitive cells in the environment^5^. In heterogeneous populations, frequency-dependent selection dynamics are observed because host cells experience variable selective pressures depending on their surrounding community, intercellular conflicts, and environmental structure. However, the nature of the toxin means that daughter cells that fail to inherit a functional viral system will themselves likely be killed by the toxin. This prevents the yeast from readily disposing of the virus (an addiction system) and places pressure on the host to evolve mechanisms for control of M and/or the killing phenotype^6–8^.

The M satellite itself is not sufficient for its own survival in a host cell: it must hijack capsid and polymerase proteins of another RNA virus (L-A) in the same host cell for propagation and toxin-antitoxin synthesis^9^. These viral genomes may be evolving antagonistically, with both M and L-A genomes competing for L-A capsid and polymerase proteins^9–12^. Together, they form a multiparty intracellular conflict, with the three genomes all capable of adapting, even while the entire host cell system is under variable selective pressure for toxin-antitoxin maintenance from surrounding cells. Killer systems evolve not only through multiparty intracellular conflict, but also at the population level via coevolution between killers and sensitive organisms in their surroundings.

Killer yeast genomes are diverse, and the mechanisms by which toxins kill also show diverse modes of action^13–15^. For example, some toxins inhibit DNA synthesis leading to cell cycle arrest (K28), while others (like K1) are ionophores that kill through misregulated ion flux across the cell membrane^16,17^. For other killers, the mechanism and molecular targets remain unclear (such as Klus)^12,18^. The K1 ionophore is perhaps the most well studied and K1 was used as selection to identify nuclear genes that, when mutated, confer <u>K</u>iller <u>RE</u>sistance^19^: the *KRE* genes. The genes identified are important for the fungal cell wall, and indeed these same mutants opened the door to studying the cell wall in molecular detail^20^. This chitin and β-glucan based cell wall is unique to fungi and is important for survival, serves structural functions, and facilitates interactions (as in biofilms). The cell wall is also the target of several antifungal drugs^21,22^. Indeed, cell wall components and ergosterol (a cellular membrane component) are the few molecular targets that nearly all antifungals target because of their fungal specificity and accessibility at the cellular periphery^23^.

In previous work, killer and sensitive *Saccharomyces cerevisiae* were experimentally coevolved, where both lineages could adapt, for 500 generations^24^. Toxin resistance arose and became fixed by generation 300. Here, we determine the genetic basis of coevolved toxin resistance, the evolutionary route of this adaptation, and tradeoffs associated with this mechanism of K1 resistance. In previous work, isogenic K1 killer and sensitive *Saccharomyces cerevisiae* were allowed to experimentally coevolve for 500 generations^24^. Evolved killer and sensitive isolates showed signatures of coevolution, with reciprocal adaptive changes in each member. Toxin resistance arose and became fixed by generation 300. Here, we determine the genetic basis of coevolved toxin resistance, the evolutionary route of this adaptation, and tradeoffs associated with this mechanism of K1 resistance.

## Results

Previously, a diploid K1 killer yeast strain was coevolved with an isogenic toxin-sensitive strain in three independent replicate populations for 500 generations^24^ (Supplemental Figure S1). While toxin resistance arose in the sensitive strain, the genetic and molecular basis of this phenotype remained unclear. Although previous genetic screens have revealed cell components necessary for toxin susceptibility, evolution experiments often reveal complementary results due to selection pressure favoring different types of mutations. The experimental design of genetic screens typically favors identification of genes whose loss-of-function results in the phenotype of interest, but gain-of-function mutations are rarely recovered. The original evolution experiment was performed in a diploid genetic background, so we reasoned that dominant mutations would be more likely to be recovered than recessive mutations, which are more likely to be selected for in haploid backgrounds. Null and loss-of-function mutations are often recessive, because the organism has a second functional copy of the gene and thus less likely to be selected in diploids.

### Toxin resistance is pervasive at 500 generations of coevolution

We isolated twelve colonies from each of the three replicate sensitive populations at the final 500-generation time point for two reasons: first to confirm the same wide-spread toxin resistance that was observed in the original publication, and second, to identify clones for use in the genetic mapping of toxin resistance (Supplemental Figure S1). At generation 500, the previous study showed that a very large proportion of the ancestrally-sensitive coevolved population was toxin resistant. We assessed toxin resistance via methylene blue plate assay (Figure 1A, see Methods). For 35/36 isolates we observed total toxin resistance when challenged with the K1 killer ancestor strain, and partial resistance to SK1, another K1 producing strain with stronger killing ability. Only one isolated clone from the final coevolution time point remained toxin sensitive. By focusing on the final time point, we sought to determine the underlying genetic solution(s) that ‘won’ under arms race selection conditions.

**Figure 1:**
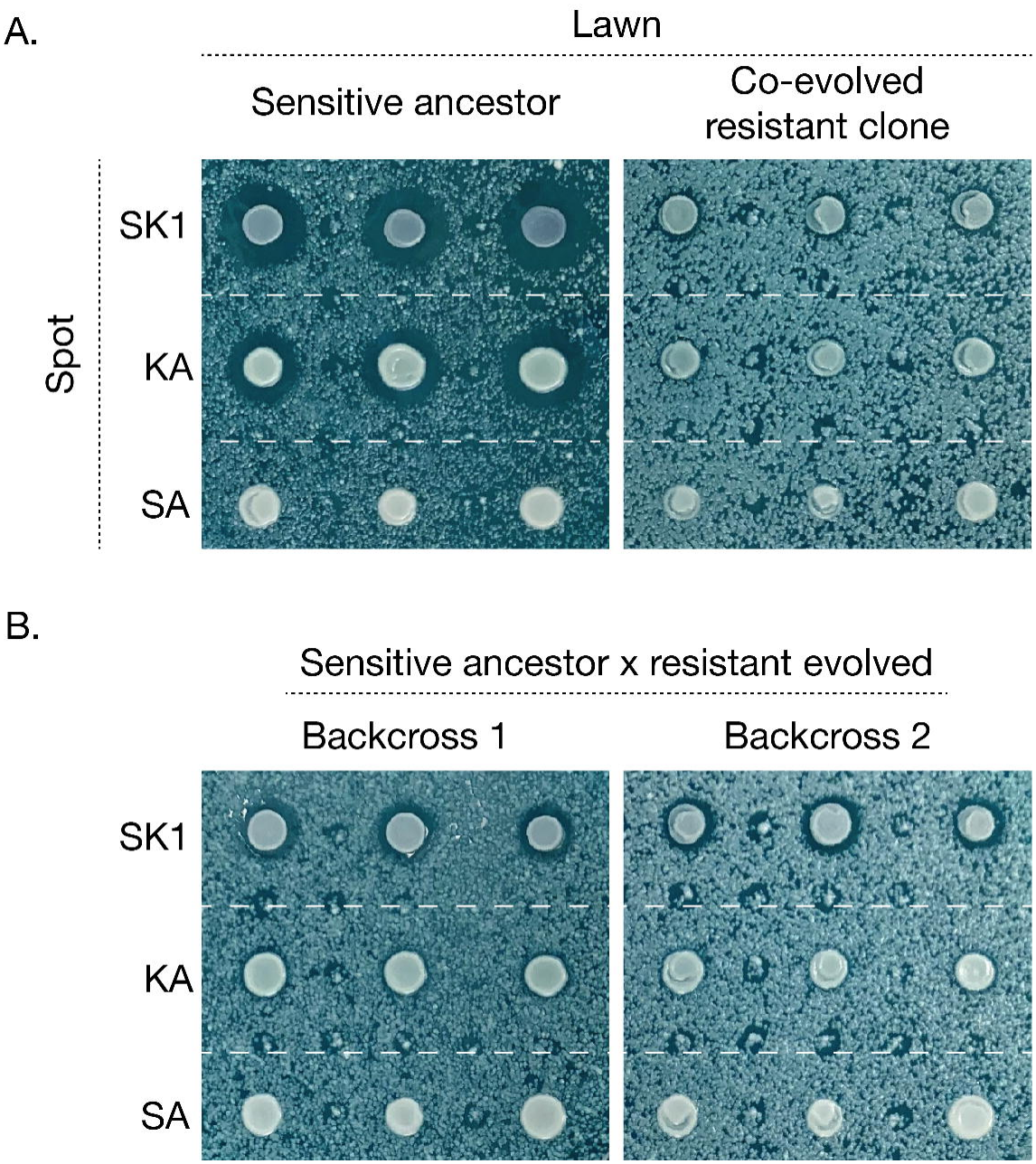
Killer toxin resistance in coevolved clones is widespread. Methylene blue killer assays were used to assess ancestral and evolved clone susceptibility to two killer strains. The killer ancestor (KA) and sensitive ancestor (SA) are from the coevolutions^24^ while SK1 is another K1 killer strain known to secrete a higher amount of toxin, yielding larger halos as a result. Tester strains are spotted on a lawn of a strain of interest (see Methods). Sensitive lawns (A) exhibit a halo around killer strain spots (KA and SK1), while non-killers exhibit (SA) no zone of clearing. Resistant clones isolated from the coevolved populations show no halo when challenged with the killer ancestor, and a significantly smaller halo in the presence of a stronger K1 killer. Shown is a representative isolate from coevolution replicate 3, at the 500 generation time point. (B) Representative heterozygous backcrossed diploids, derived from resistant haploid spores from strains shown in panel A: all exhibited similar toxin resistance as the initial evolved clones they were derived from.

### Toxin resistance is genetically dominant

To investigate the genetic architecture of coevolved toxin resistance, we sporulated three resistant isolates from each replicate population (Supplemental Figure S1). The ancestral strain background is diploid, so segregation analysis can reveal the number of contributing loci associated with toxin resistance. Prior data suggested that more than one mutation might be required, and that historical contingency may shape the steps needed to evolve toxin resistance. Consistent with prior work^24^, we observed 2:2 inviability in the haploid progeny, regardless of which evolution replicate they came from, (Supplemental Figure S1, S2, Supplemental Table S1), suggesting the background shared over each replicate evolution had a recessive lethal mutation. The viable haploids from all clones in this study included a mix of both toxin-sensitive and -resistant progeny (Supplemental Table S1), indicating, that the lethal mutation is not linked to, nor required for, toxin resistance in a haploid background. We noted that in all cases both viable spores in a tetrad were either both toxin-sensitive, or toxin-resistant; this is consistent with the ditype inheritance pattern observed with two independently segregating, but both centromerically linked, loci^25^.

For further confirmation, we performed backcrosses between viable resistant haploids and haploids derived from the sensitive ancestor. For six isolate lineages (two per replicate coevolution), three to five biologically independent backcrosses were performed with resistant evolved haploids crossed with sensitive ancestor haploids (16 backcrosses in total). All heterozygous diploids generated (21 in total) were toxin resistant, irrespective of originating population the clone was isolated from (representative example in Figure 1B), indicating that the mutation(s) underlying resistance is genetically dominant, for all isolates tested regardless of replicate evolution.

### Toxin resistance is a monogenic trait

To further investigate the genetic architecture of evolved toxin resistance, we sporulated 12 backcrossed resistant strains (four strains per replicate evolution) and measured haploid toxin resistance for 4-12 tetrads per cross. In all cases toxin resistance was inherited 2:2, consistent with a single gene underlying toxin resistance in all lineages tested (Supplemental Figure S2, Supplemental Table S1).

### Bulk segregant analysis reveals *SSK1* polymorphism correlated with resistance in all replicate evolutions

To identify the evolved mutation(s) underlying toxin resistance we used bulk segregant analysis (BSA) on haploid spores derived from clones from either population 1 or 2^26^. Briefly, haploids derived from each of the 12 diploid backcrossed clones were pooled based on killer toxin resistance or sensitivity. These pools were whole genome sequenced as were the haploid parents of the backcrossed diploid. Variants were called in each parent genome respectively, and then allele frequencies of segregating mutations were assessed in each pool of progeny. For both backcrosses, only one coding mutation showed 100% of the resistant parent mutation in the resistant pool and 100% of the sensitive parent allele in the sensitive pool: a single missense mutation in the gene *SSK1* (Figure 2, Supplemental Figure S3). This C to T mutation at nucleotide 1457 leads to a Gly to Ser amino acid change at residue 625. The mutation falls within the regulatory response domain of Ssk1, the response regulator downstream of Sln1 in a two-component system that activates the HOG osmotic stress pathway^27^.

**Figure 2:**
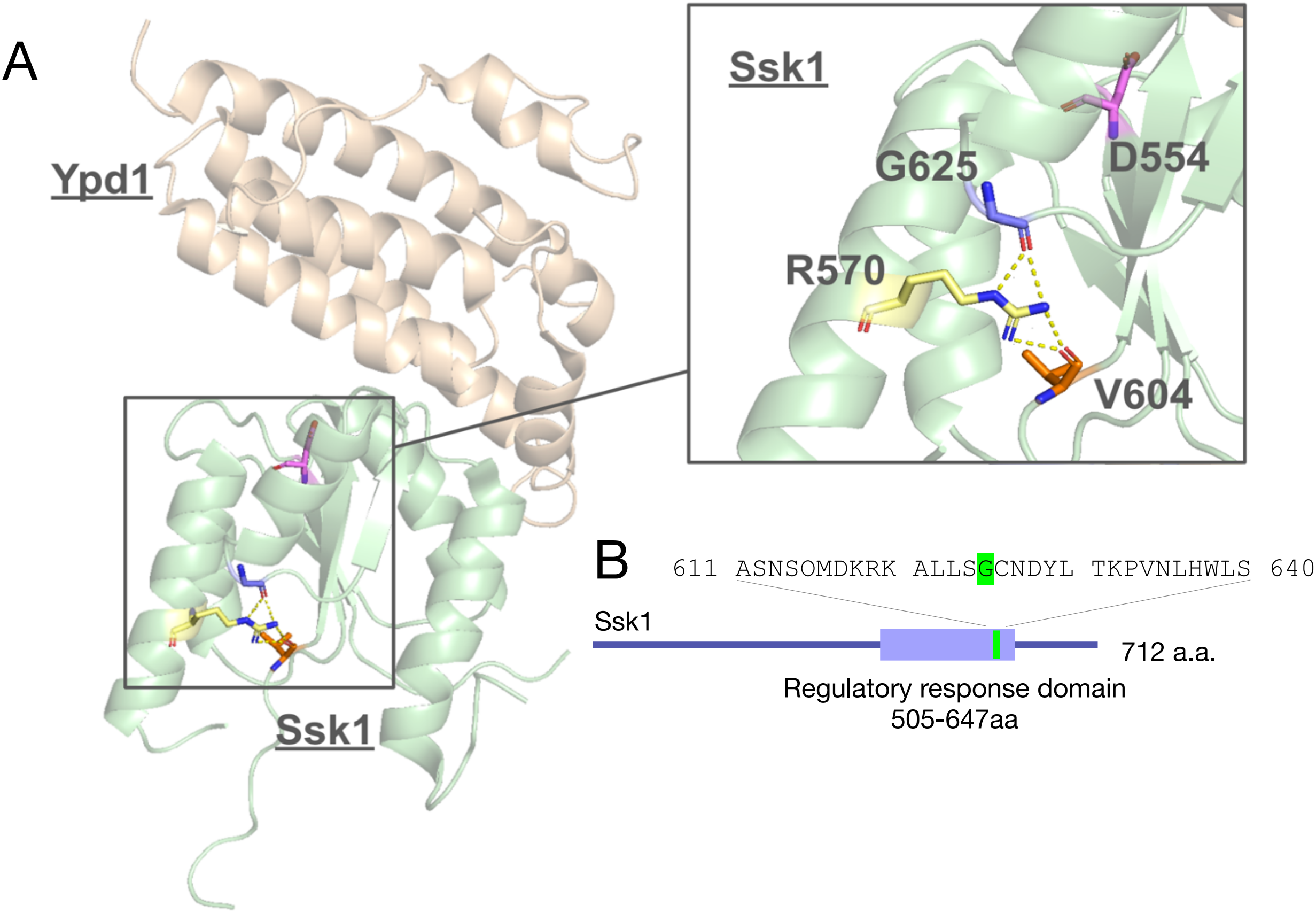
Ssk1-Gly625Ser falls within the regulatory response domain of HOG pathway two component system. (A) Ssk1 is a membrane-associated response regulator that sits upstream of the HOG osmotic stress response MAPK signaling cascade^27^. The evolved polymorphism at residue 625 (green) falls in the phosphorelay regulatory response domain (RRD) (purple), but not at the residue that is phosphorylated (Asp554)^28,29^. (B) Partial crystal structure of Ssk1-W638A RRD with Ypd1. Ssk1-Gly625 falls in the RRD, but is not thought to interact with Ypd1 (beige) ^30–32^. G625 (blue) is also not thought to interact with D554, the residue phosphorylated by Ypd1(pink). Rather, G625 is in a loop region and the carbonyl may hydrogen-bond with an evolutionary conserved residue R570 (yellow) in an adjacent alpha helix.

### *SSK1* missense mutation is both necessary and sufficient for toxin resistance

We used allele swaps to confirm that the *SSK1* missense mutation is responsible for coevolved toxin resistance (Figure 3, Supplemental Figure S4). To test if the Ssk1-Gly625Ser allele is necessary for toxin resistance in the evolved haploid parent, we reverted the endogenous *SSK1* allele to the ancestral version (henceforth called ‘wildtype’ or ‘WT’ *SSK1*; see Methods). Reverting the *SSK1* allele to the ancestral version restored toxin sensitivity to a similar level as the sensitive ancestor indicating that the Ssk1 variant is necessary for coevolved toxin resistance (Figure 3A).

**Figure 3:**
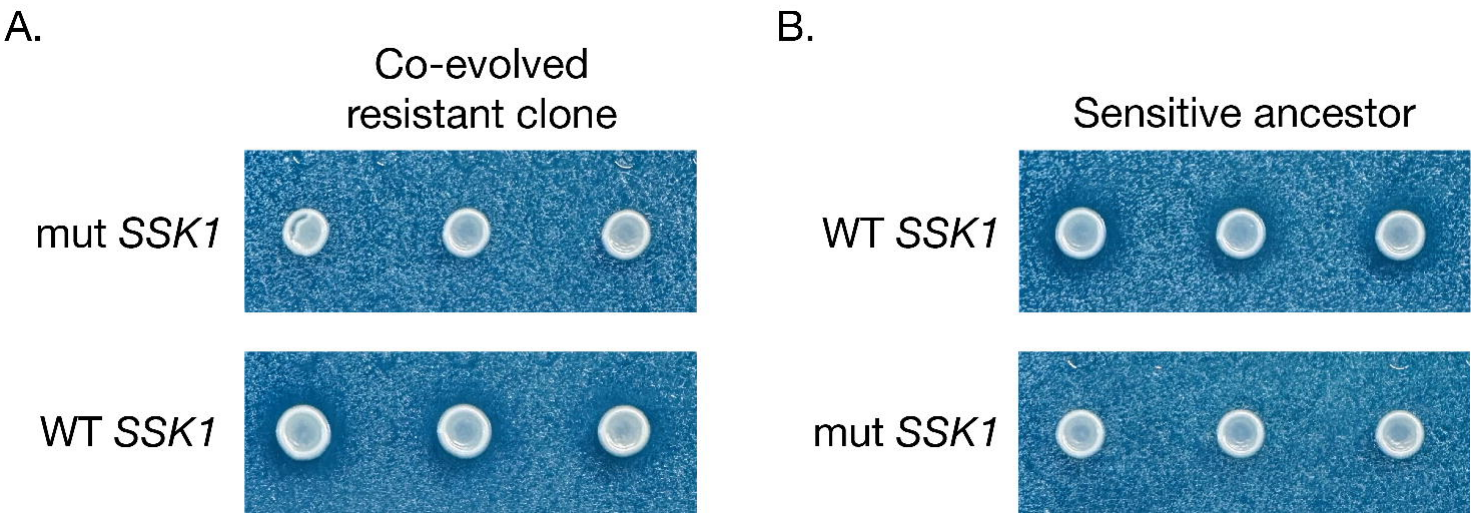
Ssk1-Gly625Ser is necessary (A) and sufficient (B) for toxin resistance. In haploid strains the endogenous locus of each strain background was edited to have either the ancestral (WT) allele or evolved (mut allele). (A) Resistant haploids derived from evolved clones (top left, one representative shown, but several biological replicates tested) the *SSK1* locus is repaired to the ancestral allele (bottom left) which restores toxin sensitivity (see Methods). B) Haploids from the ancestor background are sensitive (top right), but editing the *SSK1* locus alone to contain the polymorphism for Ssk-Gly625Ser is sufficient to confer toxin resistance (bottom right).

Reciprocally, introducing the Ssk1-Gly625Ser allele into a sensitive haploid ancestor strain conferred toxin resistance, demonstrating that this point mutation alone is sufficient to confer toxin resistance (Figure 3B). These data confirm that this specific point mutation in *SSK1* underlies the coevolved toxin resistance in more than one replicate coevolved population.

### Population sequencing reveals *SSK1* likely arose prior to selection

The presence of the same *SSK1* mutation in replicate populations suggests either that this shared mutation is due to convergent evolution with the alleles arising independently, contamination between evolution replicates, or shared population history with the Ssk1-Gly625Ser mutation being present in the founding populations of all replicates, then recurrently selected. To test between these possibilities, we performed population sequencing of samples from all three replicate populations at 100-generation intervals to measure allele frequency at the *SSK1* locus over time (Figure 4).

**Figure 4:**
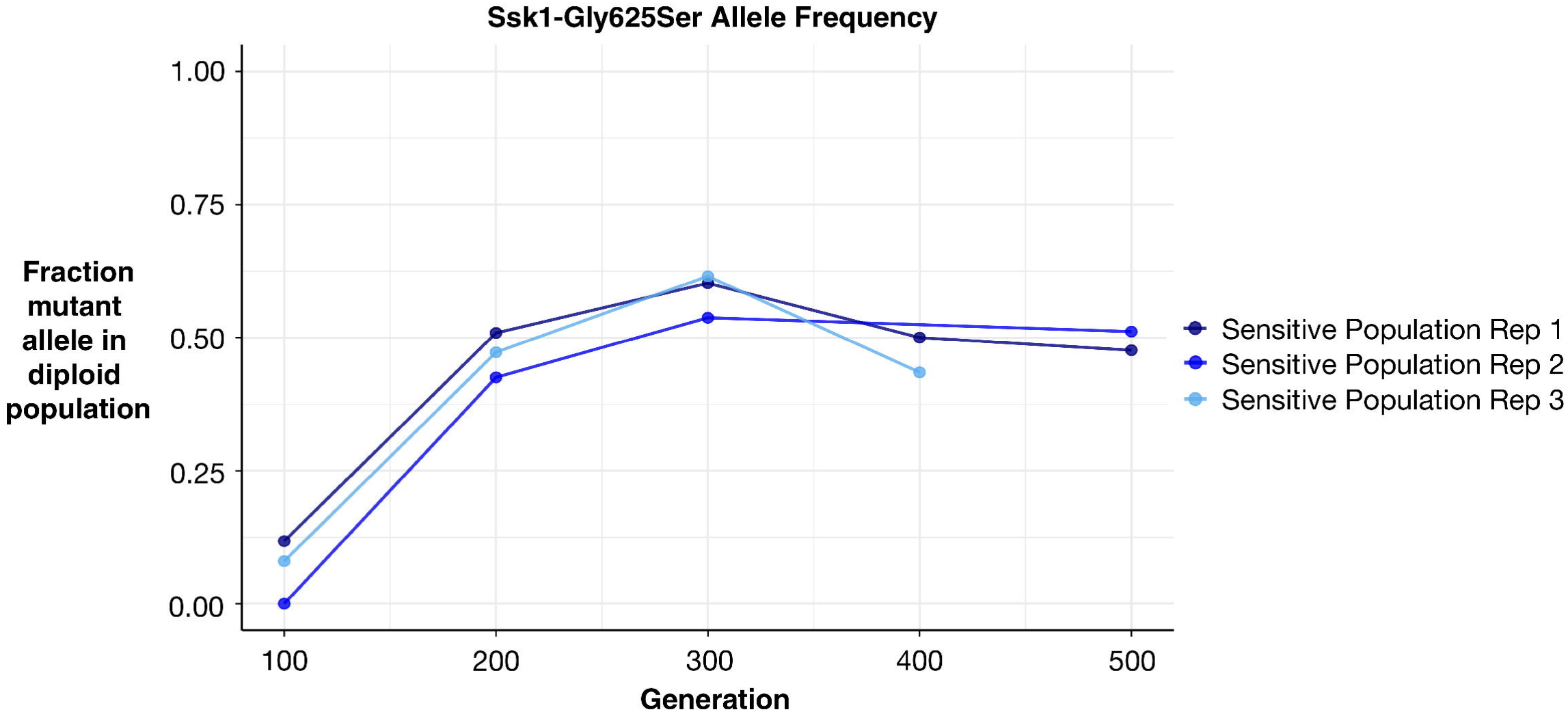
Ssk1-Gly625Ser rises to fixation in all replicates. The earliest timepoints (100 generations) of all sensitive lineages had the same *SSK1* polymorphism, suggesting that this mutation arose in the founding population then used to seed all coevolutions.

Population sequencing revealed that Ssk1-Gly625Ser was present in multiple replicate populations at appreciable levels as early as the 100-generation time point (Figure 4). This suggests that this mutation was a rare variant in the founding population used to seed all evolutions for the original experiment. Under coevolution conditions, this mutation swept the population and reached fixation in all replicates: 50% allele frequency in a diploid population is expected if 100% of the population is heterozygous for the mutant allele. This pattern is consistent with *SSK1* mutation being the primary toxin resistance mutation in all coevolved populations.

### Chromosome I aneuploidy correlates with evolved lineage recessive inviability

The sequencing data also revealed that chromosome I (ChrI) monosomy is frequent within multiple evolved populations. The ancestral strain was initially diploid, but coverage plots indicate that the entirety of ChrI has roughly half the coverage of other chromosomes by read depth, such as generation 500 (Figure 5). These data support the prior study’s hypothesis that aneuploidy underlies the often-observed spore inviability.

**Figure 5:**
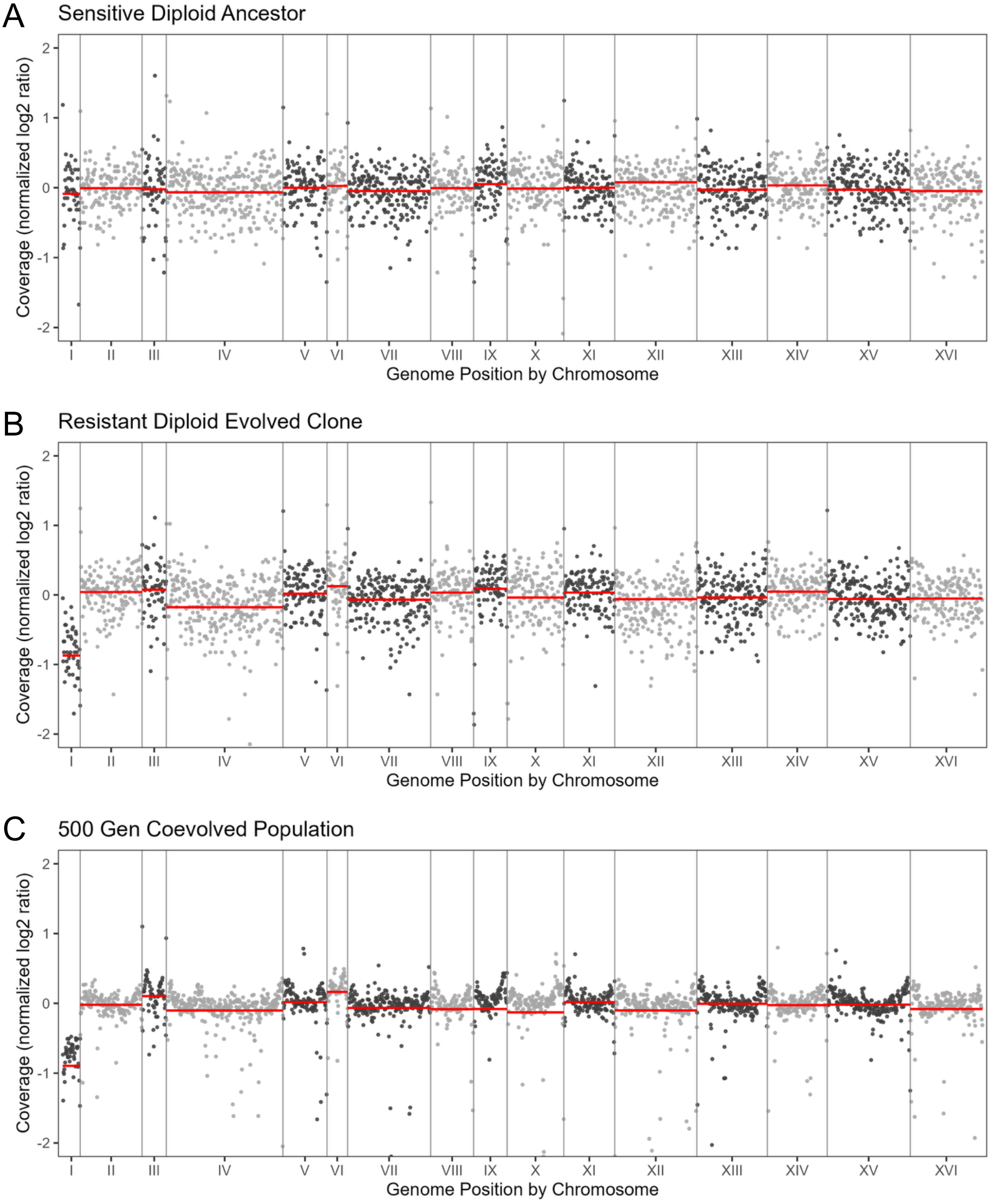
population depth of coverage suggests widespread Chromosome I aneuploidy. Population sequencing was analyzed for normalized depth of coverage across the whole genome, as was the sensitive ancestor and two clones used in subsequent phenotyping and backcrosses. While the ancestor is euploid (A), the resistant diploid clones show whole chromosomal aneuploidy at ChrI (B) and the final time point population sequencing data shows this is likely widespread (C).

We sporulated the sensitive ancestor strain and haploids were assessed for both viability and toxin resistance. The sensitive ancestor strain did not exhibit the same haploid inviability defect, in line with the idea that the observed inviability shared across replicates was most likely due to a founder mutation that arose and was used to seed all of the replicates in the original evolution experiments. No time zero population is available for reanalysis, however, so there is the possibility that this mutation(s) arose recurrently in all replicates early in the experiment. As the populations are not barcoded, there is no way to retrospectively disambiguate rare founder mutations from convergent evolution giving rise to the same mutation recurrently over the three replicates.

In our tetrad dissections, we recovered ditype segregation patterns often seen when two loci are both centromere-linked but on different chromosomes (one underlying inviability and one for toxin resistance). A whole-chromosome aneuploidy is always centromere linked, and the *SSK1* locus (YLR006C) is just ∼10kb from the centromere on chromosome XII. This places *SSK1* in the pericentromeric region that is crossover-repressed during sporulation. The segregation patterns match what we would expect if ChrI aneuploidy and *SSK1* are the causative loci for inviability and toxin resistance, respectively. Taken together, these population sequencing results also strongly suggest that standing variation in the founding cell populations is a major contributor to the adaptive outcomes recovered at the final stage of the coevolutions. From our data it is unclear if the ChrI aneuploidy is a passenger mutation that arose early, or if ChrI aneuploidy itself confers a different benefit in the evolution growth conditions, separate from toxin susceptibility as was previously thought^24^.

### Ssk1 is a regulatory response element in an osmotic stress response pathway

The characteristic function of Ssk1 is as the response regulator in a two-component system that activates the High-osmolarity glycerol (HOG) pathway^27–29,34^. This well-studied MAP kinase cascade eventually turns on a suite of genes that protect against hyperosmotic stress. The HOG osmotic stress pathway is activated through two upstream signaling arms, one of which is the Sln1 phosphorelay branch^29,34^ (Supplemental Figure S6). The mutation Gly625Ser falls within the regulatory response domain of Ssk1^35^. Given that the K1 killer toxin is an ionophore reported to kill through dysregulated ion flux over the cell membrane^17,36^, we hypothesized that this point mutation might be activating the HOG pathway, allowing mutant cells to be preemptively ‘poised’ to survive the stress of encountering a nearby K1 toxin-producing cell. Such activation would be consistent with its being dominant.

### Transcriptional analysis indicates the resistant *SSK1* allele is *not* acting through canonical downstream HOG genes

Because the genes known to be regulated by the HOG pathway are well-described, we used RNAseq to investigate the transcriptional profiles of Ssk1-Gly625Ser relative to the WT allele in the sensitive ancestor strain background. We hypothesized that this mutation might be a hypermorphic or overactive, allele. Note, knocking out *ssk1* leads to increased killer toxin sensitivity for a different but similar acting killer toxin, K2^38^. By contrast, overexpression of the Ssk1 protein can cause inviability, due to phospho-misregulation and constitutive HOG pathway activation^27,34^. However, the toxin-resistant polymorphism instead shows increased activation of several genes associated with the cell wall integrity pathway (Figure 6, Supplemental Table S2)^39,40,37^. These transcriptional changes occur even under rich media conditions, without additional external stressors, suggesting these may be constitutive changes driven by Ssk1-Gly625Ser (Figure 6, Supplemental Figure S7).

**Figure 6:**
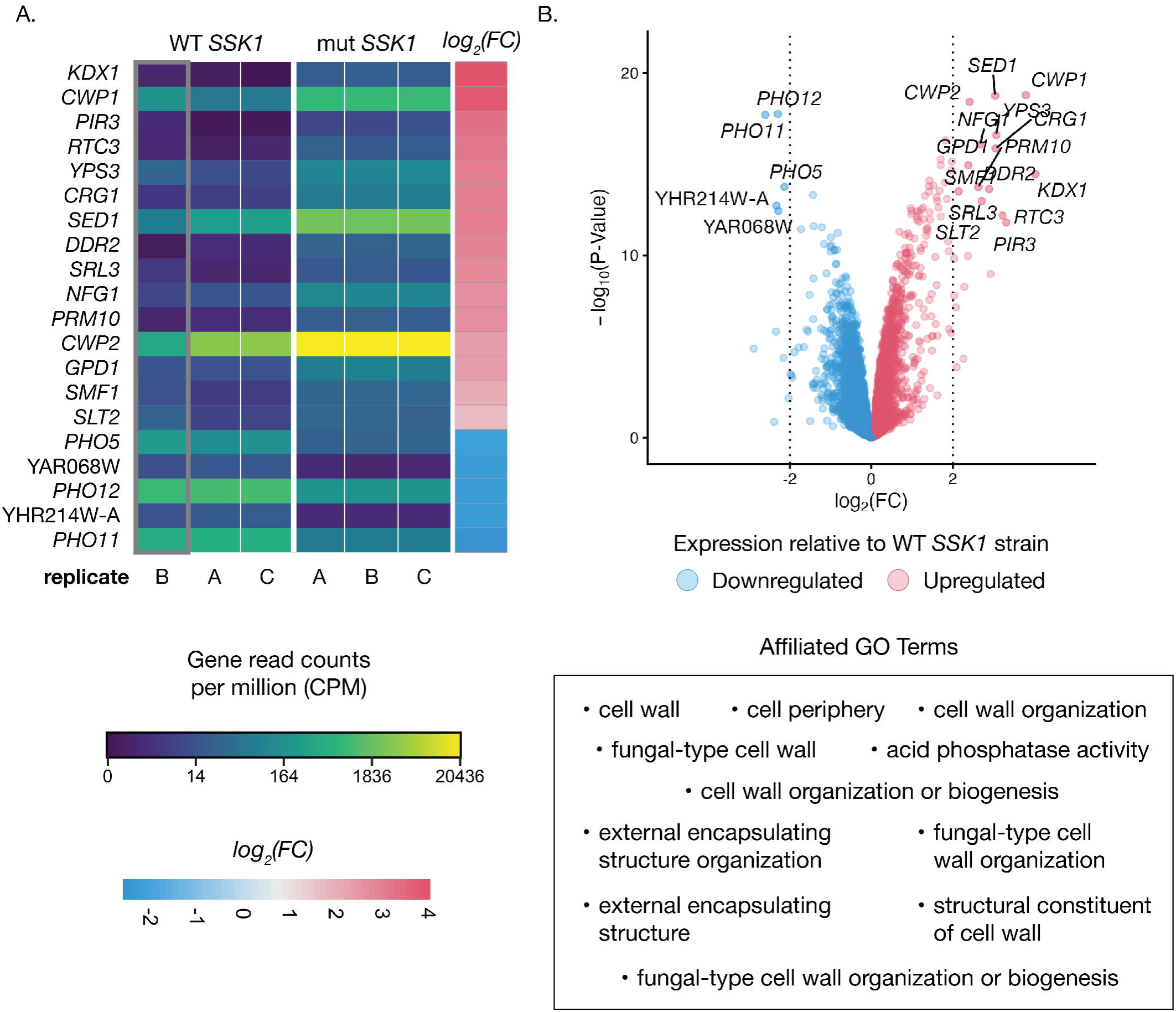
RNA expression levels in YPD indicate Ssk1-Gly625Ser changes regulation of cell wall related genes, not canonical HOG pathway genes. (A) heat map of the most differentially regulated genes between genotypes that meet a threshold of at least 4-fold expression difference and fell in the most significant 1% of p-values as determined by quasi-likelihood F-test (p<1.3e-06 or lower) (B) Volcano plot showing genes that are significantly differentially regulated by genotype: red indicates upregulated in the mutant vs. the wildtype *SSK1* allele, while blue is expressed lower in the mutant vs. wildtype *SSK1*. Analysis of the WT and mutant *SSK1* allele strains in otherwise isogenic strain backgrounds suggests that many transcriptional differences occur in rich media without stress, and that these changes are not regulating typical genes downstream of Ssk1 in the HOG pathway. Rather, the most differentially expressed genes are enriched for cell wall functions (see Supplemental Table S2 for GO term analysis).

### Ssk1-Gly625Ser: evidence for cascade crosstalk and signaling tradeoffs

Genes that were expressed more highly in the mutant included <u>C</u>ell <u>W</u>all <u>P</u>roteins *CWP1* and *CWP2* as well as other genes important for cell wall remodeling like *SED1* and *PIR3*^41–46^. These genes are known targets of the cell wall integrity (CWI) pathway and canonically lie downstream of transcription factor *RLM1* activation^41^. However, *RLM1* itself did not show notable expression differences by genetic background (supplemental data). Interestingly, one of the other most differentially expressed genes is *KDX1. KDX1* is the paralog of *SLT2*, the canonical activator of *RLM1*^47,48^. *SLT2* also showed mild differential expression, but not nearly to the same degree as *KDX1*. Previous studies have seen coactivity of the HOG and CWI pathways, but the known points of crosstalk have not previously included *SSK1*^37,49,50^

Of the genes downregulated in the mutant relative to the WT Ssk1 strain, the most notable were the <u>PHO</u>sphate metabolism genes *PHO11*, *PHO12* and *PHO5*. These genes encode periplasmic proteins that are often down regulated during cell wall remodeling and secretory stress^51–57^. They are not known to share regulation or to interact directly with any members of the CWI or HOG pathways. It is possible these *PHO* expression changes are due to indirect effects of the mutant upregulating the cell wall integrity pathway and changes in secretory pathway traffic^39,58^. Others have observed that stress-induced changes in endoplasmic reticulum and secretory pathway traffic can lead to compensatory reduction in *PHO11*, *PHO12* and *PHO5*^59–61^. However, from our data alone, we cannot eliminate the possibility that a more direct regulatory link associated with Ssk1-Gly625Ser may exist.

### Phenotypic tradeoffs associated with toxin resistant allele: collateral sensitivity to cell wall and membrane stress

Because of the difference in regulation of CWI-related genes, we challenged the toxin-resistant Ssk1-Gly625Ser mutant with other stressors, including those known to impact the fungal cell wall and cell membrane (Figure 7, Supplemental Figure S8)^62,63^. Even under the high stress conditions of 1.5M salts, there was only a very modest difference in growth between the mutant and WT allele. We challenged the strains with both sodium and potassium salt, as the K1 toxin is thought to disrupt potassium ion flux in particular^64^; however, there was no robust difference in salt tolerance, regardless of cation. The mutant allele exhibits little growth difference relative to the ancestral allele, and if anything, the evolved allele may be slightly *more* sensitive to salt stress, suggesting the *SSK1* mutant allele is not broadly protective and may even come at a slight tradeoff in salt tolerance. The RNAseq data indicate the mutant is not changing cell physiology through constitutive changes to typical HOG pathway targets, and the phenotypic data suggest that even under osmotic stress the output of the HOG pathway is not discernibly different.

**Figure 7:**
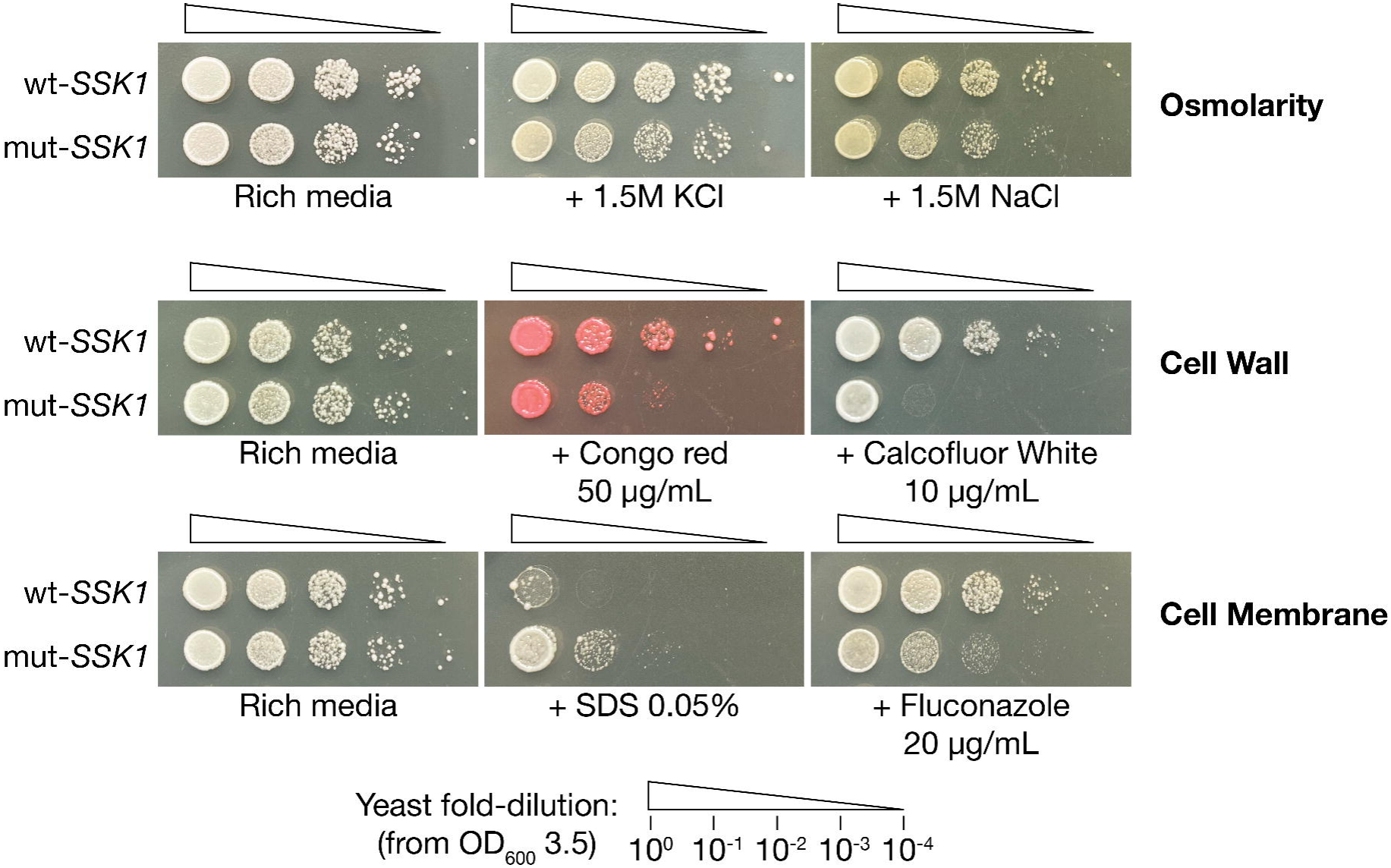
Ssk1-Gly625Ser alters sensitivity to cell wall and cell membrane stress. Isogenic strains containing either the reference *SSK1* or evolved toxin resistant allele were challenged with stressors. Briefly, 10-fold serial dilutions of standardized cultures were spotted on different media to establish relative growth between strains (see Methods). Conditions were chosen to test salt tolerance (top row), as well as compounds known to disrupt either the fungal cell wall (middle row) or cell membrane (bottom row of photos). The evolved allele is protective against killer toxin and SDS, shows very little difference in salt tolerance, but comes with a substantial tradeoff in sensitivity to Congo red, calcofluor white and fluconazole.

By contrast, the phenotypic differences between *SSK1* alleles under cell wall and cell membrane stress are striking. Congo red and calcofluor white are both dyes that bind the fungal cell wall, and at high concentrations inhibit yeast growth by targeting the beta-glucans and chitin, respectively^62,65,66^. Ssk1-Gly625Ser mutants have collateral sensitivity to both. By contrast, the mutant allele is somewhat protective against SDS detergent stress, which disrupts the cell membrane. We tested if Ssk1-Gly625Ser was more broadly protective against membrane stress regardless of molecular target, but at the cost of cell wall vulnerabilities. Fluconazole disrupts fungal membranes by inhibiting ergosterol production^67^. The Ssk1-Gly625Ser allele is more sensitive than the ancestral wild-type allele to fluconazole, the inverse of what was observed with SDS. Together these results establish that the toxin-resistance allele is not broadly protective, and that of the compounds tested, only SDS and killer toxin protection are shared, and indeed this resistance comes with significant tradeoffs in the ability to withstand other diverse stressors.

### Most differential gene expression occurs with or without environmental stress

Because of the striking growth differences between the WT and mutant *SSK1* alleles on media containing Congo red or SDS, we assessed gene expression of both *SSK1* genotypes in rich media (without stress), and under SDS and Congo red (CR) stress at both 20 minutes and 2 hours of exposure. Most of the differentially expressed genes were due to genotype, rather than being unique to a particular stress condition as we saw above (Figure 8, Supplemental Table S2 and Figure 6). Under both Congo red and SDS many of the same genes were seen up- or down-regulated (Figure 8a, volcano plots), though the degree of difference varied by genotype (Figure 8b, heat map).

**Figure 8:**
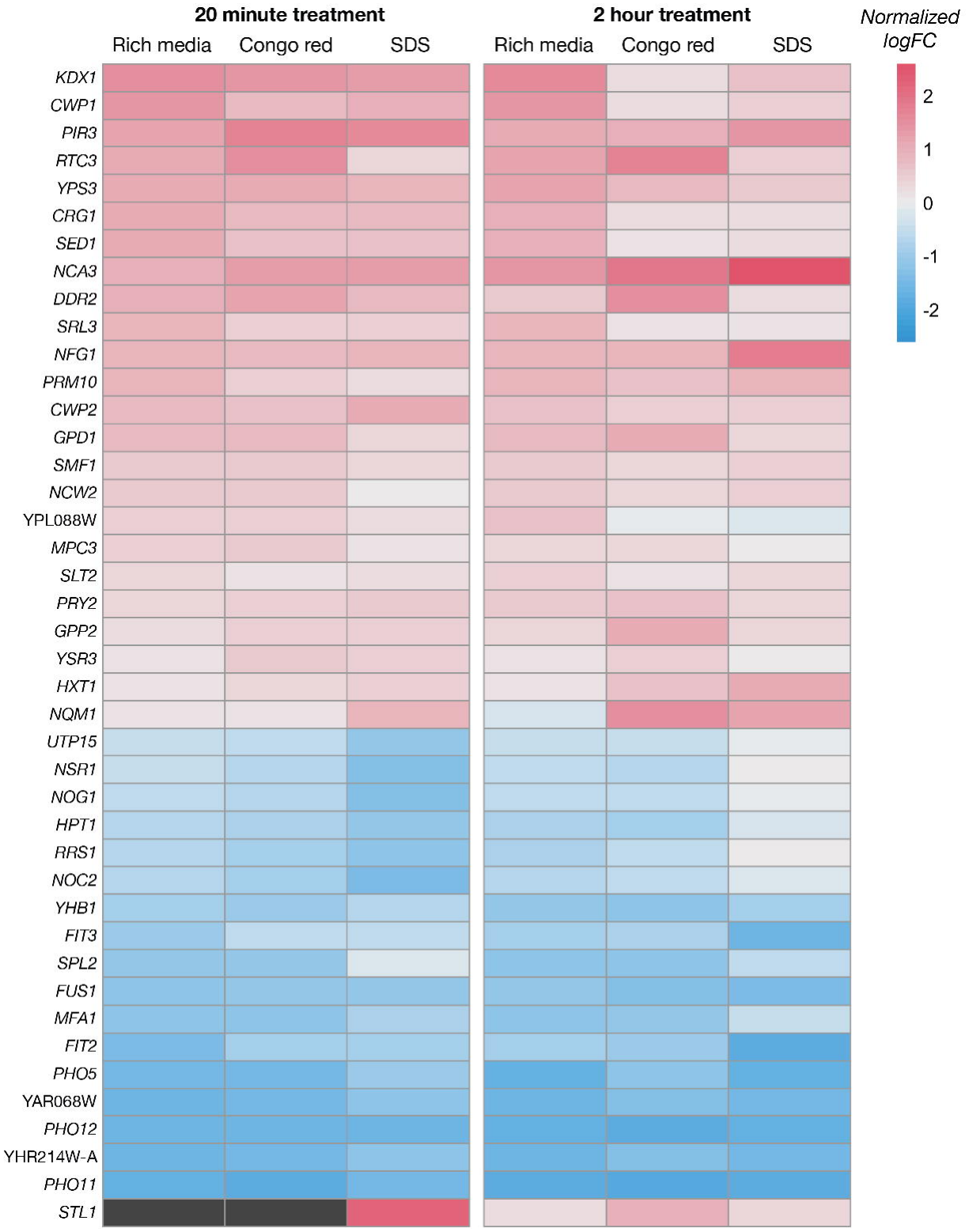
Many of the same genes are differentially regulated between *SSK1* mutant vs. WT strains, regardless of stress condition; these differentially regulated genes are significantly enriched for cell wall GO terms. We investigated differential gene expression by RNAseq of the *SSK1* mutant and WT strains. Most differentially regulated genes were the same regardless of stress condition. A) Above we show genes upregulated in the mutant in red, and with lower expression in the mutant in blue. Genes that had at least 4-fold expression differences and were in the most significant 1% of genes (p< 1.3e-06 or lower) are labeled in each panel. The top left panel are the same data as figure 6, presented for comparison with the other media conditions. B) **Heat maps of the most differentially expressed genes by genotype and condition.** The same data as in figure 8A are visualized as degree of fold change. Red is more highly expressed in the *SSK1* mutant, while blue indicates fold decrease in expression. Black tiles indicate that for that sample the read depth was below the limit of detection, but the gene is included because of large expression changes between other samples.

In spite of the *SSK1* genotype driving the bulk of the transcriptomic differences under any condition, there are some expression changes unique to how each *SSK1* background responds to SDS or Congo red (Table 1). We compared the differentially expressed genes that were unique to a genotype when responding to a particular stress. We sampled at both 20 minutes and 2 hours of stress exposure to capture both the immediate and sustained expression responses. We filtered out genes that showed less than a 4-fold change in expression and included genes in the most significant 1% p-values (p< 1.3e-06 or lower) by quasi-likelihood F-test (see Methods). After 20 minutes in SDS, strains carrying Ssk1-Gly625Ser had differential expression of genes more associated with oxidoreductase (NAD+ regulation) by GO term analysis, while the WT allele showed more differential expression for genes impacting chitin location. By 2 hours the protective mutant allele strain showed greater activity associated with ROS and oxidative stress response, while the SDS-sensitive WT allele had an enrichment in genes related to hexokinase activity. Interestingly, both strains showed changes in ribosome structural components, although by different genes.

**Table 1.** Genes that are differentially expressed depending on stress condition. Although many genes are differentially expressed between all media conditions, there are subsets of genes unique to specific conditions. These genes meet the same thresholding criteria as above (also see Methods).

| time | 20 min | 20 min | 20 min | 20 min | 2 hour | 2 hour | 2 hour | 2 hour |
| condition | congo red | congo red | SDS | SDS | congo red | congo red | SDS | SDS |
| genotype | *SSK1* WT | *SSK1* mut | *SSK1* WT | *SSK1* mut | *SSK1* WT | *SSK1* mut | *SSK1* WT | *SSK1* mut |
|---|---|---|---|---|---|---|---|---|
| genes differentially regulated | *CMK2* | n/a | *EMG1* | *ALD3* | *AFR1* | *AAH1* | *CBF5* | *ATO2* |
|  | *DIA1* |  | *GLK1* | *EGO4* | *CRH1* | *AMS1* | *GLK1* | *BDH2* |
|  | *SRL3* |  | *GPD1* | *FMP33* | *CWP1* | *DBP2* | *GPD1* | *DCS2* |
|  | YBR056W-A |  | *GSC2* | *FMP45* | *FLC2* | *FBP26* | *GTT1* | *DDR2* |
|  | YDR034W-B |  | *GYP7* | *GAD1* | *GFA1* | *FMP33* | *HAS1* | *FMP16* |
|  |  |  | *HPT1* | *GLC3* | *KTR2* | *GPD1* | *HOR7* | *FMP33* |
|  |  |  | *MPC3* | *GSY2* | *PRM10* | *HPT1* | *HXK1* | *FMP48* |
|  |  |  | *NCW2* | *HMT1* | *PRM5* | *INA1* | *IGD1* | *GND2* |
|  |  |  | *PDR10* | *HOR7* | *PUN1* | *LEU9* | *INH1* | *GPG1* |
|  |  |  | *PHM6* | *MSC1* | *SED1* | *NQM1* | *LIA1* | *HSP31* |
|  |  |  | *PUG1* | *PNC1* | *SLT2* | *PET10* | *MPC3* | *HSP42* |
|  |  |  | *PUN1* | *PUT1* | *YPS3* | *PHM6* | *MRT4* | *HXT5* |
|  |  |  | *RCN1* | *RFU1* |  | *PHO11* | *NCW2* | *MOH1* |
|  |  |  | *RCN2* | *RGI1* |  | *PHO12* | *PDR15* | *NCA3* |
|  |  |  | *RCR1* | *RTA1* |  | *PLB2* | *PRB1* | *NIP7* |
|  |  |  | *RPL22B* | *RTN2* |  | *RKI1* | *PUN1* | *NQM1* |
|  |  |  | *RRP5* | *SOL4* |  | *RTC3* | *RPL31B* | *PRX1* |
|  |  |  | *SDS24* | *STF2* |  | *STF1* | *RPS17B* | *RPA49* |
|  |  |  | *SRP40* | *TFS1* |  | *TIP1* | *RPS1B* | *RPL12A* |
|  |  |  | YDR406W-A | *UTP15* |  | *UBI4* | *RPS7B* | *RPL24A* |
|  |  |  | *YPS1* | *YNL134C* |  | YER062C | *RPS9B* | *RPL8B* |
|  |  |  |  |  |  | YHR097C | *SER3* | *RPS18B* |
|  |  |  |  |  |  | YMR103C | *TDA1* | *RPS22A* |
|  |  |  |  |  |  | YMR315W | YBR056W-A | *RPS24A* |
|  |  |  |  |  |  |  | YER062C | *RPS24B* |
|  |  |  |  |  |  |  | YFR052C-A | *SPI1* |
|  |  |  |  |  |  |  | YNL208W | *TSA2* |
|  |  |  |  |  |  |  | *YPS1* | YNR014W |
| affiliated GO terms | ns | ns | chitin localization, plasma membrane, cell periphery | oxidoreductase, NAD+ | Cell Wall | Hydrolase | Ribosome, hexokinase activity, mannose metabolism | Ribosome, thioredoxin peroxidase (ROS response) |

Under Congo red conditions, very few genes were uniquely differentially expressed after 20 minutes of exposure, but at 2 hours the protective WT *SSK1* strain showed cell wall remodeling genes were impacted (as is expected), while the Congo red sensitive Ssk1-Gly625Ser strain showed uniquely increased activity of hydrolase-associated genes. Some esterases (like Tip1) are associated both with stress response and the cell wall, while several phosphatases identified here are also membrane or periplasmic space associated (such as Pho11 and 12).

Altogether, the expression data show that Ssk1-Gly625Ser affects cellular signaling, regardless of external stress. These constitutive cellular changes appear to be protective under killer toxin exposure but may come at the cost of maladaptive physiology and/or impaired cellular response under other stresses. Although some genes highlighted below (Table 1) do show condition- and genotype-specific expression differences, the overwhelming majority of the data suggest that the constitutive changes in cell wall regulation that Ssk1-Gly625Ser cells experience are beneficial in the presence of K1 killer toxin and SDS but comes at a cost in the presence of Congo red and other stressors.

## Discussion

Here we map a mutation that underlies killer toxin resistance: a missense mutation in the two-component response regulator *SSK1*. We subsequently explored the tradeoffs associated with this laboratory adaptation and found that the evolved resistance allele comes with notable collateral sensitivities, particularly to cell wall targeting compounds. Under high selective pressure, such as in laboratory co-culture with a killer for hundreds of generations, mutations that relieve that pressure are beneficial and can sweep in a population. Under conditions where the pressure comes from a population that can counteradapt, this can lead to molecular arms races in which both lineages are constantly experiencing sweeps, involving reciprocal rounds of mutation and selection^68^. This is in contrast to other selection regimes. Arms races with ever-escalating selection pressure can fix alleles with tradeoffs that would be unsuccessful without conflict. Our data suggest that perhaps less costly solutions are possible than Ssk1-Gly625Ser. By leveraging killer yeast, a tractable system that includes both extracellular toxins, and intracellular viral burden, we were able to tease apart one aspect of the molecular outcome of evolution in the presence of competing selective pressures from both intra- and intercellular conflicts^37^.

By choosing clones from a late stage of the coevolution experiment, we sought to identify the predominant ‘winning’ toxin-resistance mutations that rose to high frequencies. The Ssk1-Gly625Ser allele rose to near fixation in all the coevolved populations. The glycine at residue 625 in Ssk1 is highly conserved across all fungi^69^, suggesting strong costs associated with alterations at this site. Tradeoffs were clearly detected under stress in our strains with mutant *SSK1*. Strict conservation of Ssk1 across fungi suggests that this residue is functionally constrained across long time scales and in variable environmental conditions^70,71^. Solutions (like the Ssk1-Gly625Ser allele) that are adaptive under laboratory selection conditions, may not be the best solution in the wild, however, where stressors are many and varied. Loss of plasticity is common in experimental evolutions but may not be the most fit or ‘elegant’ adaptive solution^72^.

We were initially surprised to recover only a single variant of *SSK1* from all coevolved populations. Indeed, we expected to be studying which of the <u>K</u>iller <u>RE</u>sistant (*KRE)* genes previously identified would be the most fit or easily evolved under coevolution conditions^19^. The previous *KRE* screen looked at loss-of-function mutations (LOF) that conferred toxin resistance, which is indeed how many of the fungal cell wall components were initially identified. Here, the experimental design instead showcased a gene not previously implicated in K1 toxin resistance. Previously, *ssk1* knockout strains were shown to be sensitive to a structurally unrelated killer toxin, K2^38^. Taken together this study showcases how experimental evolution studies complement genetic screens, and the necessity of exploring more complex genetics than null alleles alone. Alleles with dominant gain of function, or separation of function mutations which preserve some functions of a gene while losing others, are sometimes easily evolved and have very real phenotypic consequences that differ from both null and WT gene function which can be readily selected. With pleiotropic and epistatic interactions, the study of null alleles alone leaves an incomplete view of complex cellular networks and adaptability^73^. Evolution, both in the laboratory and in natural populations, provides additional context for understanding gene function, and genetic network structures and interactions. Studying gene variants to understand molecular functions and tradeoffs has implications for how we study and treat human disease.

In this study we see a single missense mutation in an upstream component of a MAPK signaling cascade that instigates a surprisingly large number of effects via changes in downstream RNA expression and associated physiology. Yeasts often adapt by MAPK cascade rewiring^74,75^. Over long evolutionary time scales, these signaling cascades offer means to ‘hardwire’ stress responses that are encountered often enough for an organism to benefit from a programmatic, plastic, and coordinated response^76,77^. Such programmed responses featuring MAPK cascades include the mating pathway, HOG osmotic stress response and cell wall integrity pathway^78^. These signaling cascades often share components but have evolved regulatory mechanisms for specificity^79,80^.

Interestingly, different species have diverse inputs and outputs of shared classic MAPK cascades^74^. For example, the filamentous/invasive growth MAPK cascade is shared among many yeasts, but the upstream input varies by species, as do the repertoires of outputs^81,82^. This highlights the importance of these networks as scaffolds for building novel responses during genome evolution.

Before these regulatory networks become refined and entrenched for response to common stressors, the modularity and overlapping outputs can supply functions under unexpected (and otherwise deadly) stresses. For example, well defined crosstalk between the pheromone response and invasive growth signaling cascades can offer partial rescue for some mutations, when a gene normally specific for one cascade ‘moonlights’ to recover a fraction of pathway functionality^83,84,37^. Within these networks small mutational jumps can sometimes have outsized phenotypic impacts. In this way, these networks offer surprisingly short adaptive paths to large phenotypic jumps and novel responses. Perhaps this evolutionary accessibility facilitates ‘high risk, high reward’ evolutionary jumps, similar to how aneuploidy can suddenly affect whole suites of gene expression at once^73,85,86^. The notable downside of this accessibility to large phenotypic jumps with small genomic changes is the short-term tradeoffs in regulation. Here we see both the downside to this accessibility in Ssk1-Gy625Ser collateral sensitivity, and how selection against a coevolving antagonist, rather than abiotic pressures, can select for altered signal cascade responses.

As a field, experimental evolution in yeasts has widely focused on abiotic stressors^87^. In these conditions, not only *what* stress is applied (e.g., temperature or nutrient limitation), but also *how* it’s applied (e.g., chemostat/continuous, or serial transfer/fluctuating) influences the adaptive solutions that most often win^72^. Fluctuation often drives loss of regulatory switches that turn cellular responses off and on, eliminating the time needed for phenotypic switching. These changes can lock cells in a state where they win by ‘anticipating’ the stress of the next cycle, but often at the cost of phenotypic plasticity when returned to normal growth or challenged by other stressors. By contrast, continuous selection favors adaptative mechanisms such as increased nutrient transporters^87^.

The selection pressures that microbes experience outside of the laboratory are more likely to be fluctuating rather than truly continuous, such as pathogens experiencing local concentrations of antibiotics taken by a patient^88^. This is true in the case of both biotic and environmental selective pressures. Stressors can vary spatially and over time (e.g., blood concentrations oscillating between drug administrations, or physical proximity to a toxin secreting cell when passaged on plates). If adaptive paths in such conditions are reproducible, inherent tradeoffs associated with resistance mechanisms could be exploited^89–91^. For example: if a drug has a common and predictable resistance mutation route under fluctuating conditions (e.g., altered cell wall remodeling), perhaps this can be leveraged in designing combinatorial therapies or sequential administration routines. ‘Trapping’ resistant lineages in states where they are vulnerable to a second line of attack could be an effective strategy to further decrease either pathogen or cancer cell populations. Knowledge of common adaptive paths to resistance could then be utilized to partially overcome the (increasingly urgent) prevalence of drug-resistant fungi^92,93^.

Additionally, evolution provides an interesting lens to explore novel therapeutic targets^94^. The primary challenge of drug development against pathogenic fungi is that fungi and metazoans, like humans, are so closely related. To date, therapies mainly target either the fungal cell wall or ergosterol, because other essential fungal components often share homology with animals^95^. Even with clinically used antifungals, off target effects and toxicity in patients is a concern^96^. With relatively few cell components that are fungal-specific, new drug targets are of interest. Two-component systems are critically important for fungal survival and plasticity, but do not have orthologs in metazoans.

Additionally, they are membrane associated making them more drug accessible. Notably, *SSK1* is required for multiple drug resistance in *Candida auris*, a yeast pathogen of concern^97^. Such information on the importance and vulnerability of *SSK1* in fungi suggest there is general utility in targeting adaptive hubs that underlie adaptability and a pathogen’s means to rewire to survive otherwise deadly stresses. Our work adds to the body of literature suggesting two component systems are a fruitful direction to explore for drug or adjuvant development and suggests signaling systems as another potential target of interest^97–99^. More broadly this work emphasizes that evolution and genetic network structures are important context when choosing molecular targets of interest, not molecular functionality alone. Novel drug targets could be identified that still fulfill essential functions, but that might have increased divergence between species due to rapid evolution driven by conflict. Although we know comparatively little about the cellular immune systems of fungi, this could perhaps be a class of functionally important, but low similarity, genes to target.

In summary, understanding how fungi fight each other, defend themselves, and adapt to overcome unexpected stresses has wide reaching implications ranging from human health to global food supply, to synthetic biology^100–102^. The molecular targets and mechanisms that fungi use to kill each other, and reciprocally the predictable ways in which they overcome these challenges, showcase the opportunities tractable systems like killer yeast offer. Yeast has long been a powerful model system, leveraged for its shared biology with humans and other eukaryotes; the future of yeast research may lie in championing yeast to explore fungal-specific biology. Finally, this work highlights killer yeast as an excitingly tractable system to tease apart competing selective pressures of both intra- and intercellular conflicts, with molecular tools that facilitate empiric study of evolutionary theory.

**Supplemental Figure S1: Experimental overview and backcrossed diploid compared to parents.** (A) Clone isolation, haploid inviability and backcross design. Viable haploids from a tetrad were always either both toxin sensitive or both resistant. (B) Phenotypes of the diploid parents of a backcross, and (C) associated backcrossed diploids. SK1, a stronger killer than the killer ancestor (KA), shows some killing ability on resistant strain lawns where the killer ancestor strain (KA) does not. SA is sensitive ancestor.

**Supplemental figure S2: Experimental design and representative tetrad phenotypes** Sporulated backcross diagram and representative phenotypic results. See Table S2 for full scoring of all crosses. The sensitive ancestor was used as a sensitive strain control.

**Supplemental Figure S3**: Integrated Genome Viewer (IGV) view of read pileup data for one bulk segregant backcross at the *SSK1* locus^33^. See supplemental BSA data for full genome variants and allele frequencies.

**Supplemental Figure S4: Allele swaps show Ssk1-Gly625Ser is both necessary and sufficient for K1 resistance.** Additional killer assay replicates with expanded views of the lawns to visualize both killer and control sensitive spots on the same lawn. A) Necessity: an evolved strain background, with the mutant (top) and WT (bottom) *SSK1* allele. B) Sufficiency: the sensitive ancestor background with WT allele (top) and mutant *SSK1* allele swap (bottom).

**Supplemental Figure S5: Ssk1-Gly625Ser allele over time, as compared to population toxin resistance**. The mut *SSK1* allele frequency (left panel) shows similar dynamics to the toxin resistance phenotype (right panel) in the coevolution. The left panel are the same data as Figure 4, and the right panel are phenotype data from^24^.

**Supplemental Figure S6: Diagram of HOG pathway.** Ssk1 (framed in blue) sits downstream of Sln1: one of the activating arms of the HOG osmotic stress pathway. Figure adapted from^37^.

**Supplemental Figure S7: Variation between RNAseq technical replicates**. The 20-minute treatment groups (A) had single samples excluded from differential expression analyses: WT *SSK1*-control replicate B, WT *SSK1*-Congo Red replicate A, mut *SSK1*-SDS replicate C. These samples had low RNA yield and show more variance within their triplicates as compared to triplicates with higher RNA concentrations. In the 2-hour treatment groups (B), there were no outlying samples with low RNA yields and no samples were excluded. R^2^ values are inset in each pairwise comparison above.

**Supplemental Figure S8: Biological and technical replicates of stress spot assays**. All assays were performed with both biological and technical replicates (see Methods). Strains are haploids derived from independently isolated replicate populations, known to have the evolved Ssk1-Gly625Ser allele, demonstrating how similar the phenotypes are even in different evolved lines. Technical replicates of representative assays are shown to demonstrate reproducibility of the assay results.

**Supplemental Table S1: Strain information and tetrad scoring results.** A table of the strains presented in this study, associated phenotypes and tetrad scoring

**Supplemental Table S2: Differentially expressed genes are enriched for cell wall GO terms.** Gene ontology analysis on differentially expressed genes shows cell wall related terms are enriched between WT and mutant *SSK1* strains in all conditions. Cell wall terms are highlighted in green.

## Methods

### Media

Yeast strain construction and handling were all performed by standard methods as previously described^103^. Yeast strains were grown in standard yeast media at 25°C unless otherwise noted for specific assays; the killer toxin is active at 25°C and all strains were handled similarly for consistency^1^. Yeast were cultured on YPAD unless otherwise noted for specific assays:1% yeast extract, 2% peptone, 2% glucose, supplemented with adenine (20 mg/L) and 2% agar for solid media.

### Population handling and clone isolation

Populations were received on filter paper and initially grown as patches on solid medium to maintain population diversity. Freezer stocks and population sequencing libraries were made from patch scraping and brief growth (∼4-6 generations) to minimize loss of diversity. To isolate independent clones, single cells were struck out from patches as soon as growth was visible, and from multiple locations on each patch. Single colonies grew and those selected for subsequent phenotyping and genotyping experiments were saved as unique strains (see strain table).

### Toxin Sensitivity Assays (Killer Assays or Methylene Blue Agar (MBA) assays)

Killer assays performed as previously described^3^. Briefly, lawn and spot strains were inoculated from single colonies and grown in liquid YPAD medium at 25°C for 48 hours. Cells were diluted to ∼6×10^5 cells in 200 µL 1x PBS and plated on methylene blue plates. Spot strains were pelleted and resuspended in 1x PBS (undiluted). 250 µL of the spot strains were placed into 4x wells in a 96-well plate. Strains were spotted onto methylene blue plates using a 48-prong replicating tool. Plates were imaged and toxin sensitivity was assessed by halo formation after 4-6 days at 25°C.

### Methylene Blue Agar Plates

2.8x YPD liquid medium was buffered to pH 4.6 using 66 mL 1.5 M sodium citrate and ∼10 mL 12 M HCl. 10 mL 0.3% methylene blue and 500 mL 2x agar were added for a final concentration of 0.003% methylene blue and a final volume of 1 L.

### Genetic crosses: selecting haploids and diploids

All diploids, both heterozygous evolved clones and backcrosses, were sporulated in SPO++ medium (1.5% potassium acetate, 0.25% yeast extract, 0.25% glucose, supplemented with amino acids). Tetrads were dissected manually on a Singer Sporeplay. For back- and intercrosses, diploid zygotes were picked manually on a Singer Sporeplay with 6-10 unique diploids isolated per haploid strain pair. Sixteen backcrosses were performed in total, and control intercrosses between sensitive ancestor haploids were performed in parallel as controls. For each evolved clone, backcrosses were performed with at least two independently derived haploid isolates; when possible, with opposite mating types to capture if parent mating type was important. In all cases mating type was unlinked and did not impact cross results.

Haploid and diploid mating types were confirmed by halo formation in the presence of known mating type tester strains; see strain table for genotype details.

### DNA preparation: Bulk Segregant Analysis (BSA) and population sequencing

For all backcrosses performed 22x tetrads were dissected. For heterozygous diploid strains YMH040 and YMH047 haploids were grown independently in 96-well plates to avoid mating or clonal interference, then overnight cultures were pooled based on toxin resistance phenotype, and DNA was isolated by Zymoresearch Yeastar genomic DNA preps (without chloroform). The haploid parents of each cross were prepared similarly for whole genome sequencing. Population patches were inoculated into liquid media and allowed to grow minimally (∼4 hours) to return to log phase for ease of lysis, while minimizing clonal interference in an effort to maintain population diversity. DNA was extracted by Yeastar kit according to manufacturer’s directions.

### Illumina Sequencing and data analysis

Both BSA and population allele frequencies were assessed by short read sequencing. Briefly, libraries were prepared by the Nextera method, multiplexed, and run on an Illumina HiSeq by Admera to generate 150 bp paired-end sequences. Demultiplexed sequences were trimmed by CutAdapt and mapped to the reference genome by bwa-mem. Before SNP calling, bwa files were processed by GATK^104^ Picard’s MarkDuplicates, samtools and mpileup. We called SNPs using GATK, both FreeBayes and HaplotypeCaller. vcftools was used for additional filtering before SNPeff was used for annotation.

### Coverage Plots

Coverage plots were created using the QDNAseq (v1.46.0) R package^105^. Briefly, non-overlapping 5kb bins were created across the *Saccharomyces cerevisiae* reference genome: BSgenome.Scerevisiae.UCSC.sacCer3. The mitochondrial genome and 2µm plasmid were removed from this analysis. All bins were set as fully mappable and GC content was corrected for using the LOESS regression method implemented in QDNAseq. All plots were generated in R v4.5.2 using ggplot2, dplyr, tidyr, Biobase, and CGHbase.

### Allele swaps

Yeast allele swaps were performed by the pop-in/pop-out method to edit the endogenous *SSK1* locus^106^. The *SSK1* variants (WT or mutant) were PCR’d, confirmed by Sanger sequencing, and Gibson assembled into an integrating vector with a counter selectable marker, URA3 (pGS80). Yeast transformations were carried out using a high-efficiency lithium acetate method^103^. Pop-ins were confirmed by PCR fragment length, and pop-outs were PCR verified and Sanger sequenced to confirm which allele remained.

### Spot assays

Overnight cultures were normalized to OD600 3.5 in fresh YPAD liquid media to a final volume of 300 µL in a 96-well plate. Normalized cultures were serial diluted 10-fold and spotted onto solid media with or without cell wall toxins using a replicating tool. Solid YPAD media was supplemented with cell wall toxins to the following final concentrations;1.5M potassium chloride (Fisher Scientific, BP366), 1.5M sodium chloride (Fisher Scientific, BP358), Congo red 50 µg/mL (VWR, ALC128371-25), Calcofluor white 10µg/mL (ThermoFisher, MP215806705), SDS 0.05% (Fisher, AM9820), Fluconazole 20 µg/mL(Millipore-Sigma, PHR1160, stock dissolved in EtOH).

Growth rates differed substantially between media, so plate images were taken at the following time points: YPAD plates 2 days, KCl 6 days, NaCl 9 days, SDS 4 days, Congo red 2 days, Calcofluor white 2 days, Fluconazole 2 days.

*RNA expression analysis:*

### Cell treatment and sample preparation

For all conditions 50 mL of YPAD were inoculated from overnight cultures to an initial OD600 of 0.05, grown to log phase (∼0.4 OD600 or about 3 doublings) then treated as below. Samples were incubated with shaking for either 20 minutes or two hours. At the end of incubation yeast were collected by filtration, the filter membrane was removed, placed in a 50 mL conical tube and flash frozen in liquid nitrogen. Membranes were stored at -80°C till RNA extraction. Three technical replicates were prepared for each treatment.

Treatments: Congo red at a final concentration of 800 µg/mL, SDS at a final concentration of 0.05%, or 1 mL of sterile water as a control.

Total RNA was extracted from cells using the hot acid phenol method with two sodium acetate-ethanol precipitations to ensure purity^103^. The total RNA was resuspended in IDTE buffer (10 mM Tris-HCl pH 7.5, 0.1 mM EDTA). 50 µL of each sample of purified RNA was treated with TURBO DNA-free™ Kit (Fisher, AM1907) following manufactures instructions to remove contaminating genomic DNA. RNA purity and quality were determined through measurement of A260/280 and A260/230 using a ThermoFisher Nanodrop machine. Further RNA quantification by Qubit fluorescence-based assay and quality assessment by Agilent TapeStation were performed by the University of Michigan Advanced Genomics Core. Purified RNA samples were stored at -80°C.

RNAseq was performed by Plasmidsaurus using short-read Illumina sequencing. Samples were prepared for submission by diluting in IDTE buffer and stabilized for transport by mixing with SEQguard™ Dino Preserve (Genovis). All samples had a minimum calculated RNA concentration of 50 ng/µL at submission.

### Sequencing data and analysis pipeline

Trimming, quality filtering, deduplication, mapping and read counts using a transcript 3’ end counting method were performed with Plasmidsaurus sequencing data service (https://plasmidsaurus.com/technical-documentation/rna). Briefly, reads were aligned to the *Saccharomyces cerevisiae* reference genome (R64-1-1). Pairwise sample correlations were assessed and R^2^ was calculated between technical replicates (see Supplemental Figure S7). The analysis pipeline uses a negative binomial model with a quasi-likelihood F-test implemented in edgePython to quantify differential expression between groups. P-values for genes are adjusted using the Benjamini-Hochberg method for false discovery rate correction.

Differential gene expression analysis was performed for each strain (*SSK1* WT or mut in the ancestral background), in three conditions (control, Congo red, or SDS) and at two time points: all of the above were performed in technical triplicate. 20-minute and 2-hour treatment experiments were performed separately, and sequenced on different runs, so are not directly compared. Three of the 18 samples from the 20-minute treatment experiment were quantified by Plasmidsaurus to have RNA concentrations less than 10 ng/µL. These low yield samples showed poor correlation with the other replicates in their group, so were excluded from differential expression analyses (see Supplemental Figure S7). Each treatment still had at least two replicate samples for comparison.

Heat maps to visualize gene read counts per million (CPM) were created with Plasmidsaurus visualization tools. All samples, including low concentration samples were included in the heat map so any variance can be visualized. Heat maps of logFC for genes of interest and volcano plots were created using the differential expression data and visualizations were generated in R v4.6.2. Pheatmap was used to visualize logFC heat maps and the following packages were used to create volcano plots; ggplot2, dplyr, and ggrepel. Adobe Illustrator was used to edit figures.

To narrow focus to only those genes with the best support for differential expression, the following criteria were used. Only genes with at least 4-fold log2(Fold Change) (logFC) were considered and when considering all p-values for differential expression generated for genes in a condition only genes whose p-values were in the lowest 1% of values were included among genes of interest. Any gene that met these criteria in at least one condition was included. The only exception depicted on the plots is the gene *SLT2,* which was included because of special relevance to the pathways being considered.

### GO Term analyses

GO Term enrichment analyses were performed using the Gene Ontology (GO) Term Finder^107,108^ tool accessed through the Saccharomyces Genome Database^109^ (https://yeastgenome.org/goTermFinder).

## Supporting information

Supplemental Figure S1 panels B and C

Supplemental Figure S7 panel A

Supplemental Figure S7 panel B

---

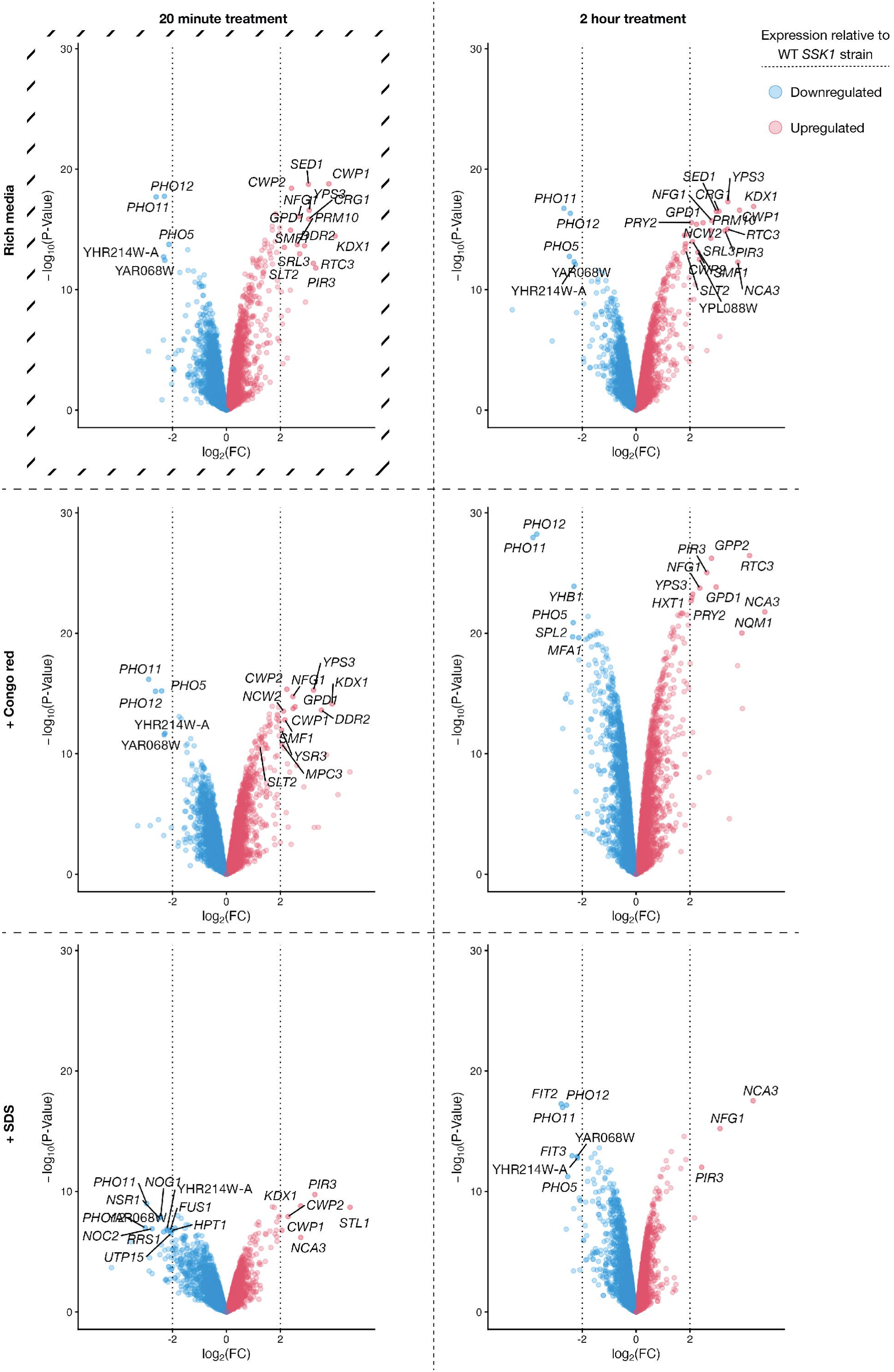

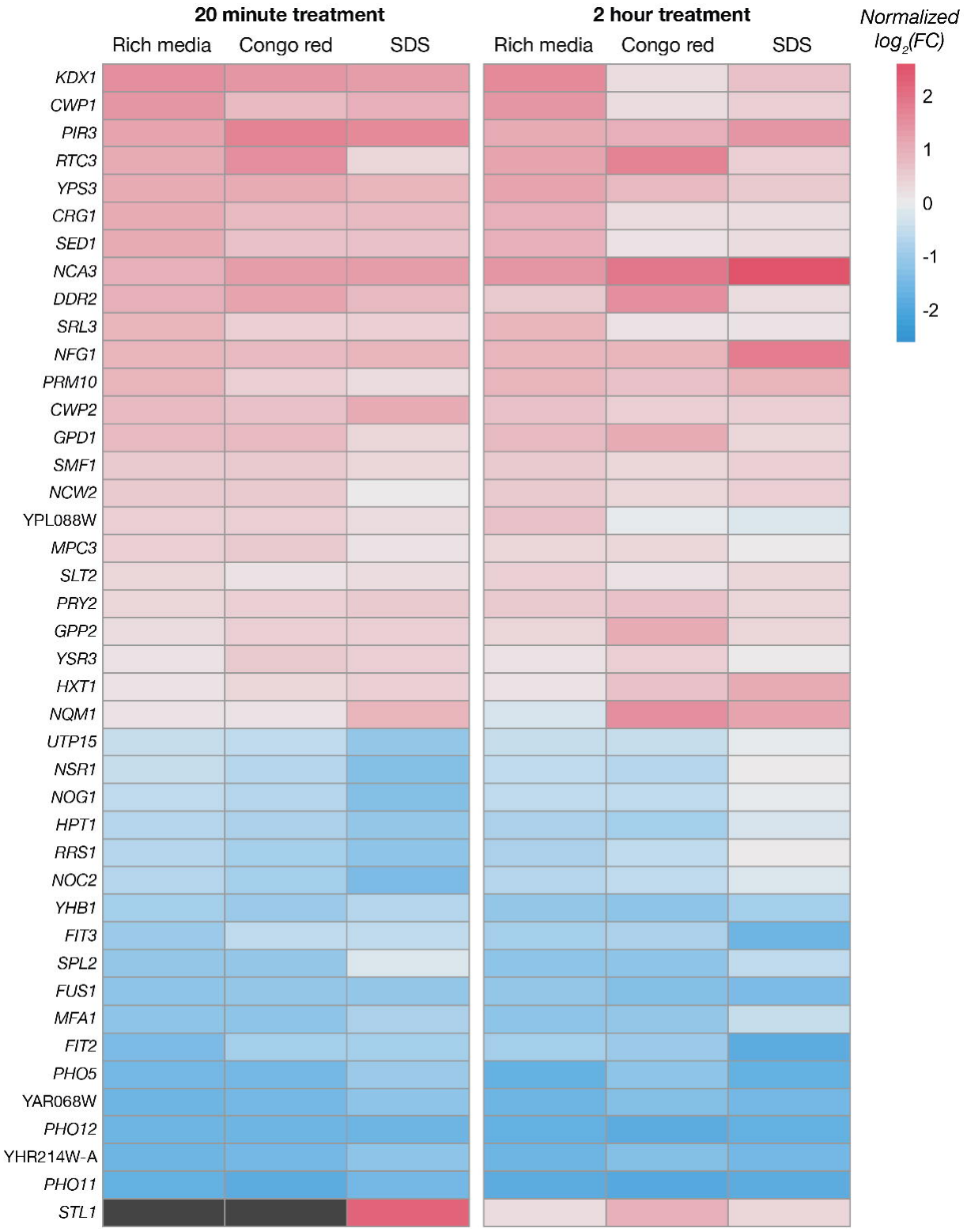

