## Supplementary figures and images for "Collateral sensitivity associated with adaptive resistance to killer yeast toxin"

### Supplemental Figure S1 panels B and C

B.

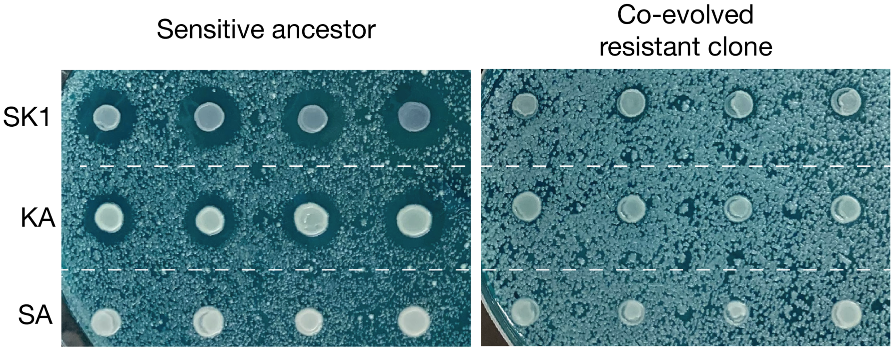

Sensitive ancestor
Co-evolved resistant clone
SK1
KA
SA


C.

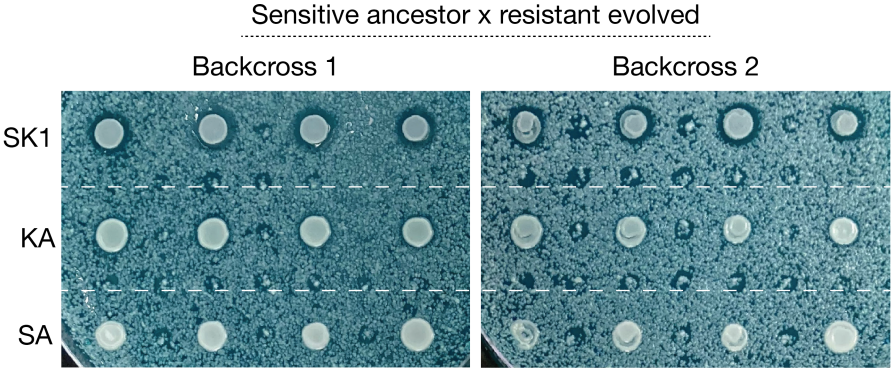

Sensitive ancestor x resistant evolved
Backcross 1
Backcross 2
SK1
KA
SA

### Supplemental Figure S1A

#### Supplemental Figure S1: Experimental overview of clone isolation and backcrosses

A

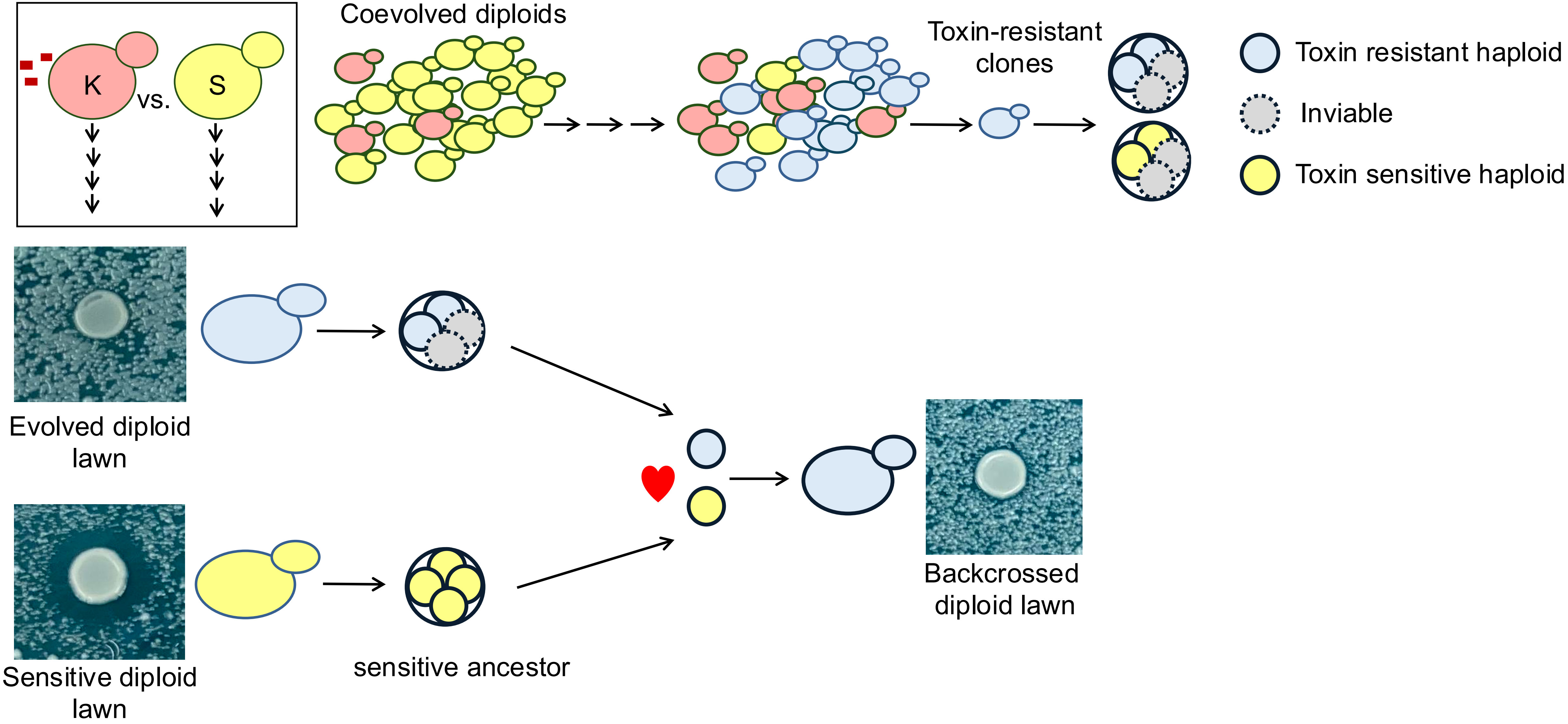

### Supplemental Figure S2

#### Supplemental Figure S2: Backcross segregation pattern suggests monogenic trait

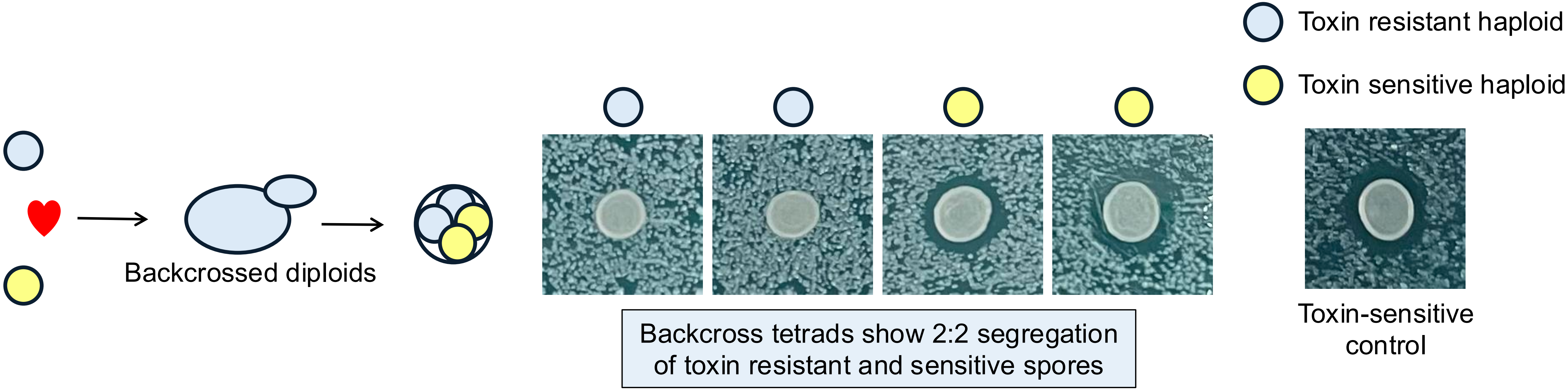

### Supplemental Figure S3

#### Supplemental Figure S3: Single coding SNP in resistant parent fixed in resistant pool

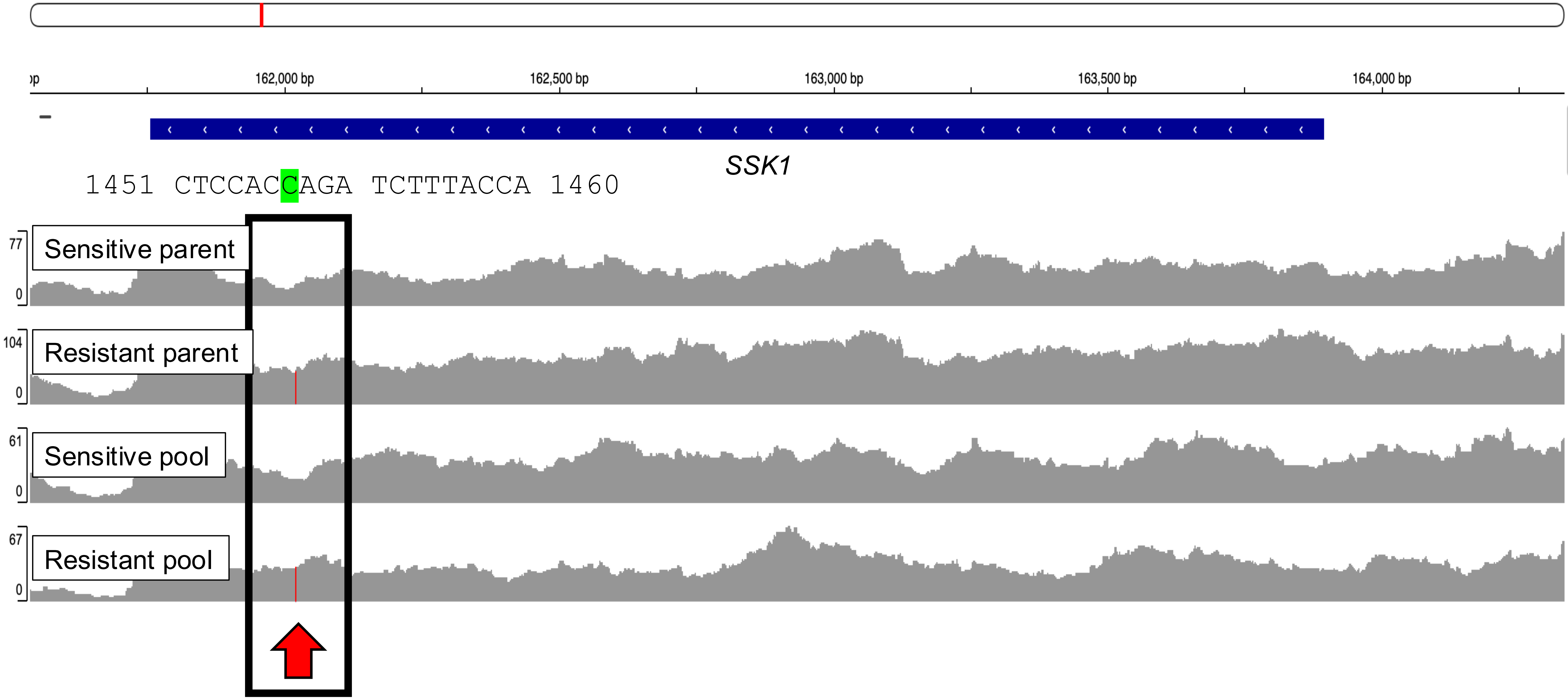

### Supplemental Figure S4

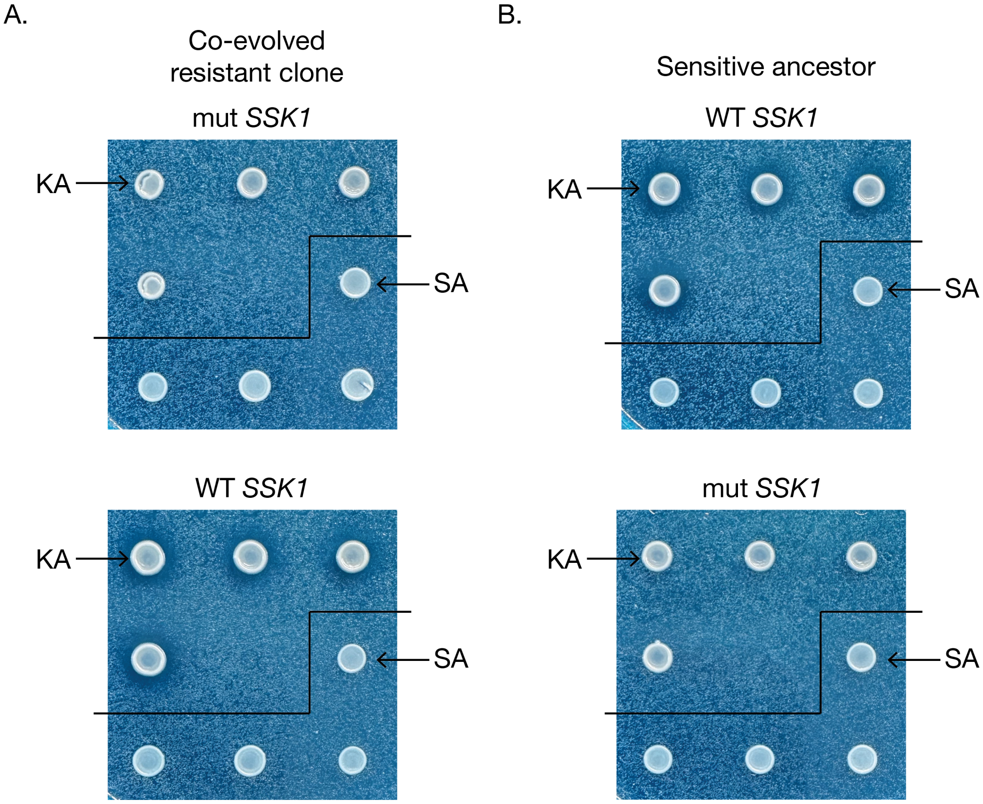

A.
Co-evolved resistant clone
mut *SSK1*
KA
SA
WT *SSK1*
KA
SA
B.
Sensitive ancestor
WT *SSK1*
KA
SA
mut *SSK1*
KA
SA

### Supplemental Figure S6

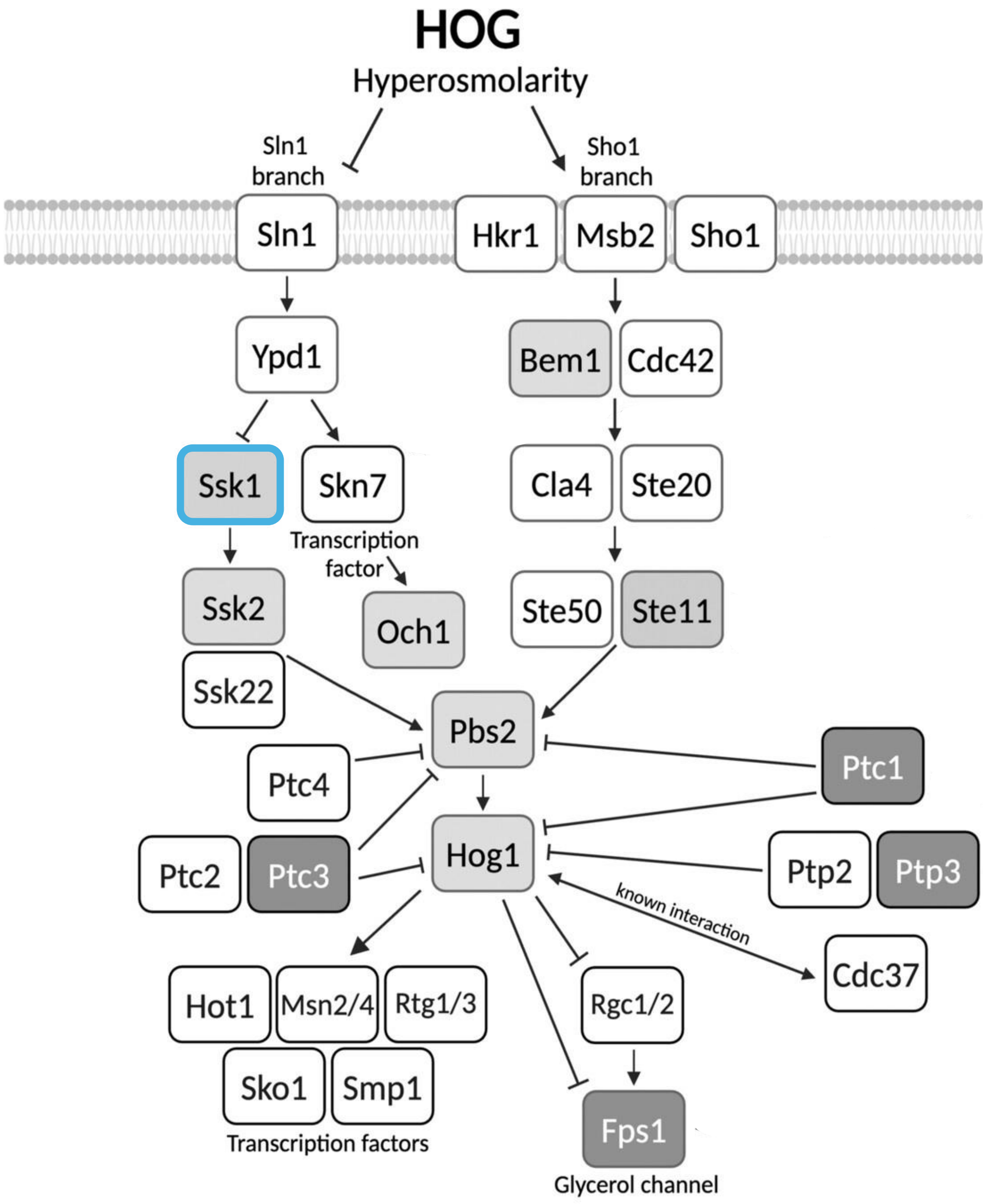

HOG
Hyperosmolarity
Sln1 branch
Sho1 branch
Sln1
Hkr1
Msb2
Sho1
Ypd1
Bem1
Cdc42
Ssk1
Skn7
Transcription factor
Cla4
Ste20
Ssk2
Och1
Ste50
Ste11
Ssk22
Pbs2
Ptc4
Ptc1
Ptc2
Ptc3
Hog1
Ptp2
Ptp3
known interaction
Cdc37
Hot1
Msn2/4
Rtg1/3
Rgc1/2
Sko1
Smp1
Transcription factors
Fps1
Glycerol channel

### Supplemental Figure S7 panel A

A.

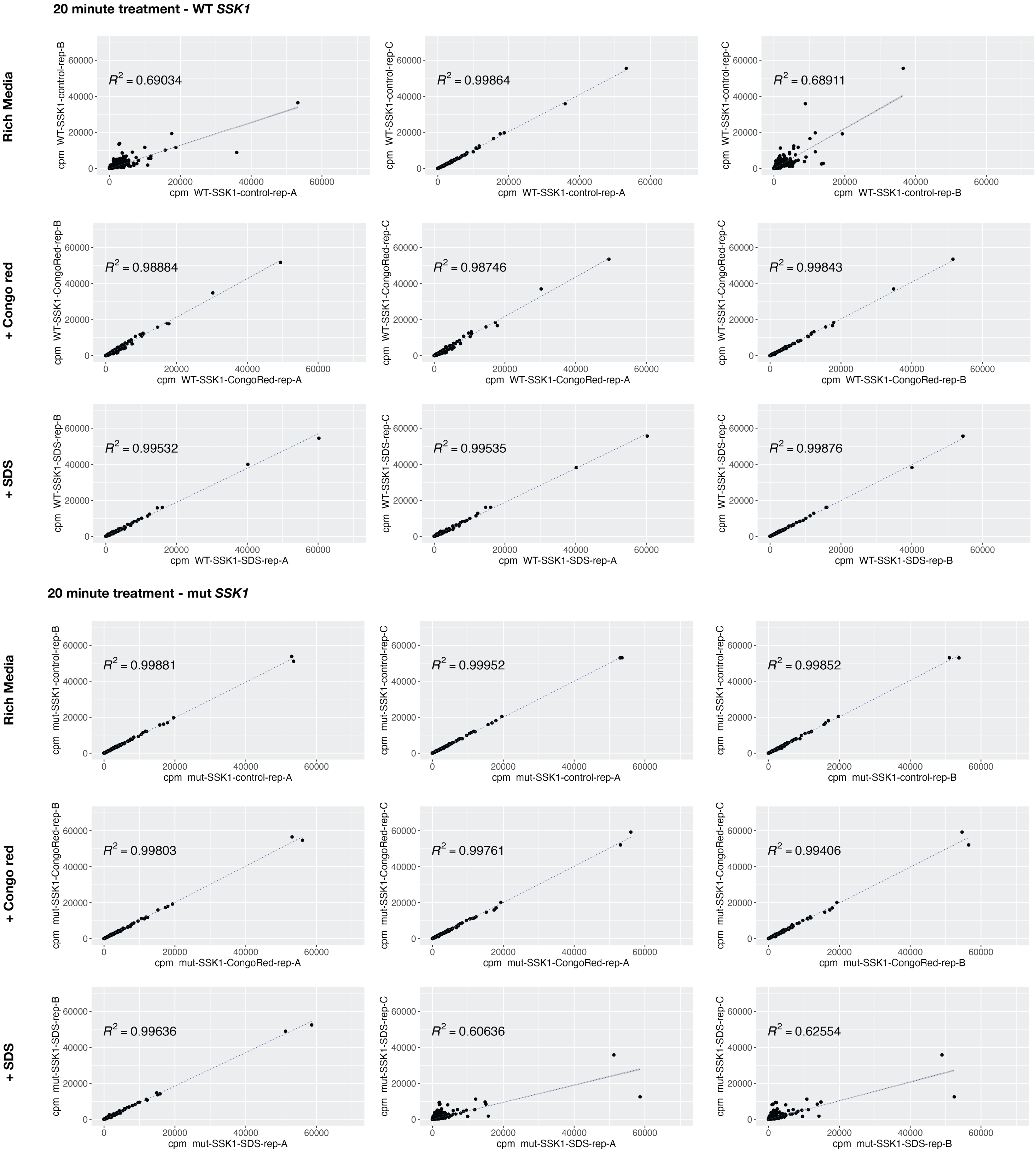

**20 minute treatment - WT *SSK1***

**Rich Media**
$R^2 = 0.69034$
cpm WT-SSK1-control-rep-B
0 20000 40000 60000
cpm WT-SSK1-control-rep-A
0 20000 40000 60000
$R^2 = 0.99864$
cpm WT-SSK1-control-rep-C
0 20000 40000 60000
cpm WT-SSK1-control-rep-A
0 20000 40000 60000
$R^2 = 0.68911$
cpm WT-SSK1-control-rep-C
0 20000 40000 60000
cpm WT-SSK1-control-rep-B
0 20000 40000 60000

**+ Congo red**
$R^2 = 0.98884$
cpm WT-SSK1-CongoRed-rep-B
0 20000 40000 60000
cpm WT-SSK1-CongoRed-rep-A
0 20000 40000 60000
$R^2 = 0.98746$
cpm WT-SSK1-CongoRed-rep-C
0 20000 40000 60000
cpm WT-SSK1-CongoRed-rep-A
0 20000 40000 60000
$R^2 = 0.99843$
cpm WT-SSK1-CongoRed-rep-C
0 20000 40000 60000
cpm WT-SSK1-CongoRed-rep-B
0 20000 40000 60000

**+ SDS**
$R^2 = 0.99532$
cpm WT-SSK1-SDS-rep-B
0 20000 40000 60000
cpm WT-SSK1-SDS-rep-A
0 20000 40000 60000
$R^2 = 0.99535$
cpm WT-SSK1-SDS-rep-C
0 20000 40000 60000
cpm WT-SSK1-SDS-rep-A
0 20000 40000 60000
$R^2 = 0.99876$
cpm WT-SSK1-SDS-rep-C
0 20000 40000 60000
cpm WT-SSK1-SDS-rep-B
0 20000 40000 60000

**20 minute treatment - mut *SSK1***

**Rich Media**
$R^2 = 0.99881$
cpm mut-SSK1-control-rep-B
0 20000 40000 60000
cpm mut-SSK1-control-rep-A
0 20000 40000 60000
$R^2 = 0.99952$
cpm mut-SSK1-control-rep-C
0 20000 40000 60000
cpm mut-SSK1-control-rep-A
0 20000 40000 60000
$R^2 = 0.99852$
cpm mut-SSK1-control-rep-C
0 20000 40000 60000
cpm mut-SSK1-control-rep-B
0 20000 40000 60000

**+ Congo red**
$R^2 = 0.99803$
cpm mut-SSK1-CongoRed-rep-B
0 20000 40000 60000
cpm mut-SSK1-CongoRed-rep-A
0 20000 40000 60000
$R^2 = 0.99761$
cpm mut-SSK1-CongoRed-rep-C
0 20000 40000 60000
cpm mut-SSK1-CongoRed-rep-A
0 20000 40000 60000
$R^2 = 0.99406$
cpm mut-SSK1-CongoRed-rep-C
0 20000 40000 60000
cpm mut-SSK1-CongoRed-rep-B
0 20000 40000 60000

**+ SDS**
$R^2 = 0.99636$
cpm mut-SSK1-SDS-rep-B
0 20000 40000 60000
cpm mut-SSK1-SDS-rep-A
0 20000 40000 60000
$R^2 = 0.60636$
cpm mut-SSK1-SDS-rep-C
0 20000 40000 60000
cpm mut-SSK1-SDS-rep-A
0 20000 40000 60000
$R^2 = 0.62554$
cpm mut-SSK1-SDS-rep-C
0 20000 40000 60000
cpm mut-SSK1-SDS-rep-B
0 20000 40000 60000

### Supplemental Figure S7 panel B

B.

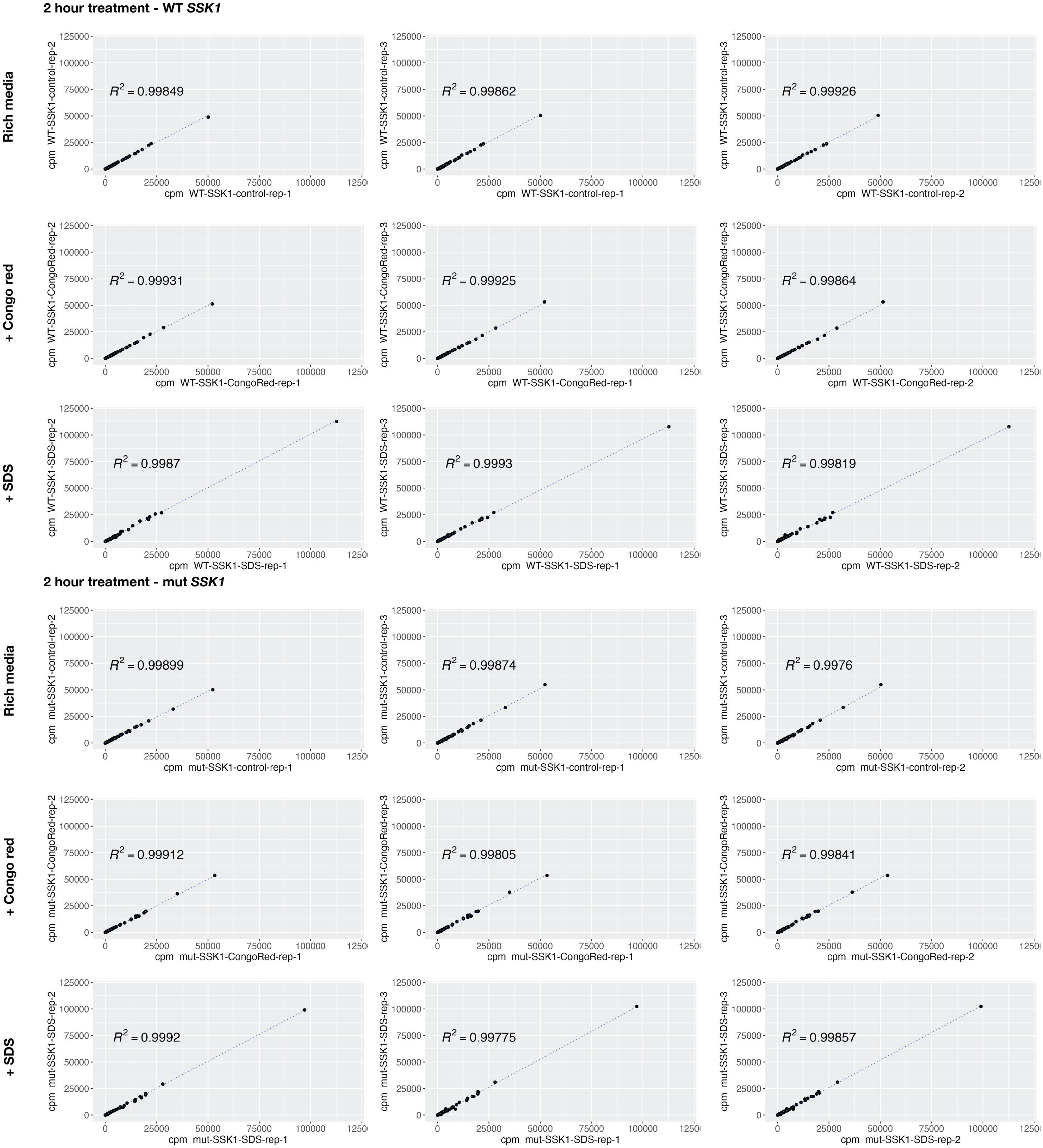


**2 hour treatment - WT *SSK1***

**Rich media**

cpm WT-SSK1-control-rep-2
125000 100000 75000 50000 25000 0
$R^2 = 0.99849$
0 25000 50000 75000 100000
cpm WT-SSK1-control-rep-1

cpm WT-SSK1-control-rep-3
125000 100000 75000 50000 25000 0
$R^2 = 0.99862$
0 25000 50000 75000 100000
cpm WT-SSK1-control-rep-1

cpm WT-SSK1-control-rep-3
125000 100000 75000 50000 25000 0
$R^2 = 0.99926$
0 25000 50000 75000 100000
cpm WT-SSK1-control-rep-2

**+ Congo red**

cpm WT-SSK1-CongoRed-rep-2
125000 100000 75000 50000 25000 0
$R^2 = 0.99931$
0 25000 50000 75000 100000
cpm WT-SSK1-CongoRed-rep-1

cpm WT-SSK1-CongoRed-rep-3
125000 100000 75000 50000 25000 0
$R^2 = 0.99925$
0 25000 50000 75000 100000
cpm WT-SSK1-CongoRed-rep-1

cpm WT-SSK1-CongoRed-rep-3
125000 100000 75000 50000 25000 0
$R^2 = 0.99864$
0 25000 50000 75000 100000
cpm WT-SSK1-CongoRed-rep-2

**+ SDS**

cpm WT-SSK1-SDS-rep-2
125000 100000 75000 50000 25000 0
$R^2 = 0.9987$
0 25000 50000 75000 100000
cpm WT-SSK1-SDS-rep-1

cpm WT-SSK1-SDS-rep-3
125000 100000 75000 50000 25000 0
$R^2 = 0.9993$
0 25000 50000 75000 100000
cpm WT-SSK1-SDS-rep-1

cpm WT-SSK1-SDS-rep-3
125000 100000 75000 50000 25000 0
$R^2 = 0.99819$
0 25000 50000 75000 100000
cpm WT-SSK1-SDS-rep-2

**2 hour treatment - mut *SSK1***

**Rich media**

cpm mut-SSK1-control-rep-2
125000 100000 75000 50000 25000 0
$R^2 = 0.99899$
0 25000 50000 75000 100000
cpm mut-SSK1-control-rep-1

cpm mut-SSK1-control-rep-3
125000 100000 75000 50000 25000 0
$R^2 = 0.99874$
0 25000 50000 75000 100000
cpm mut-SSK1-control-rep-1

cpm mut-SSK1-control-rep-3
125000 100000 75000 50000 25000 0
$R^2 = 0.9976$
0 25000 50000 75000 100000
cpm mut-SSK1-control-rep-2

**+ Congo red**

cpm mut-SSK1-CongoRed-rep-2
125000 100000 75000 50000 25000 0
$R^2 = 0.99912$
0 25000 50000 75000 100000
cpm mut-SSK1-CongoRed-rep-1

cpm mut-SSK1-CongoRed-rep-3
125000 100000 75000 50000 25000 0
$R^2 = 0.99805$
0 25000 50000 75000 100000
cpm mut-SSK1-CongoRed-rep-1

cpm mut-SSK1-CongoRed-rep-3
125000 100000 75000 50000 25000 0
$R^2 = 0.99841$
0 25000 50000 75000 100000
cpm mut-SSK1-CongoRed-rep-2

**+ SDS**

cpm mut-SSK1-SDS-rep-2
125000 100000 75000 50000 25000 0
$R^2 = 0.9992$
0 25000 50000 75000 100000
cpm mut-SSK1-SDS-rep-1

cpm mut-SSK1-SDS-rep-3
125000 100000 75000 50000 25000 0
$R^2 = 0.99775$
0 25000 50000 75000 100000
cpm mut-SSK1-SDS-rep-1

cpm mut-SSK1-SDS-rep-3
125000 100000 75000 50000 25000 0
$R^2 = 0.99857$
0 25000 50000 75000 100000
cpm mut-SSK1-SDS-rep-2

### Supplemental Figure S8

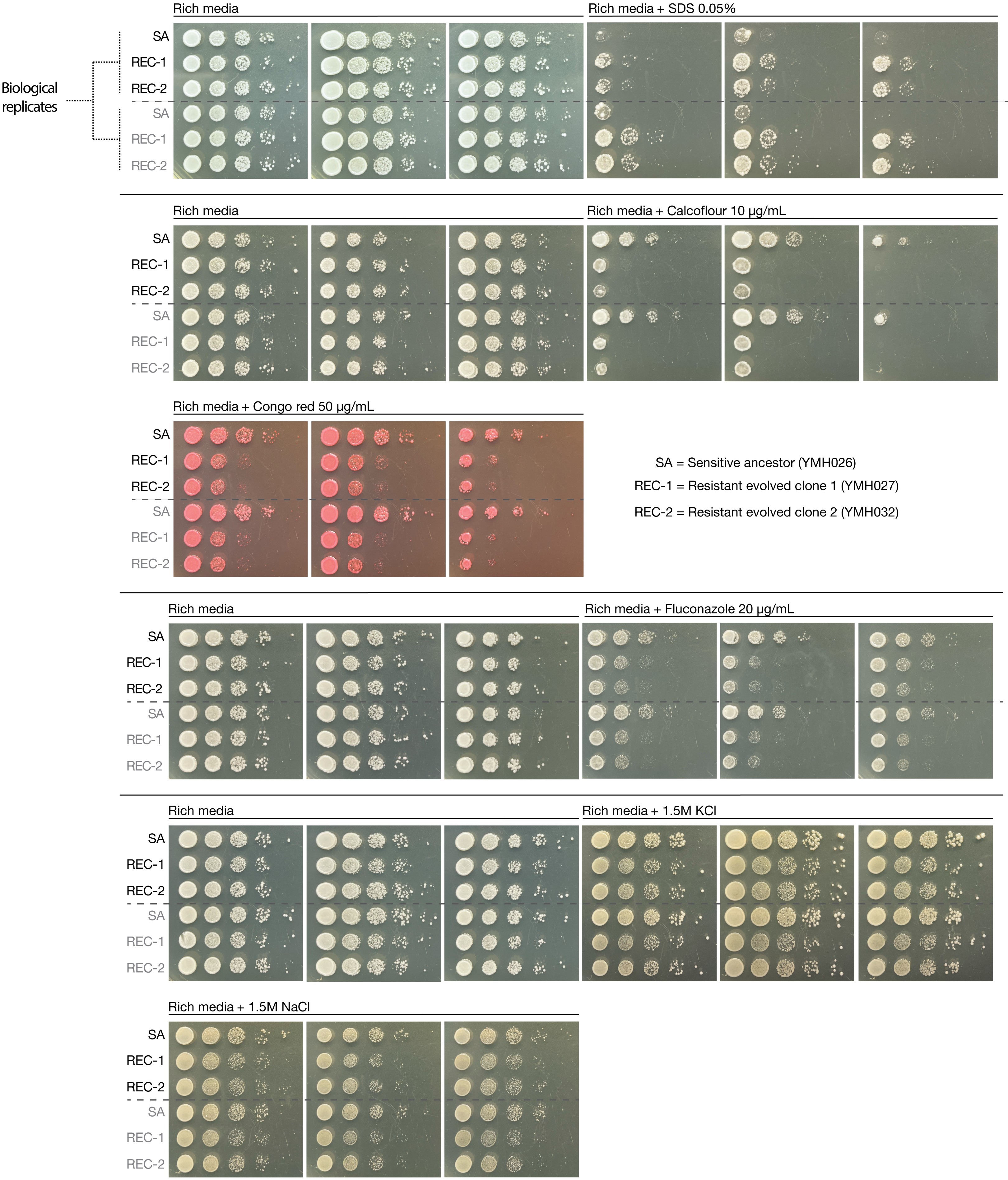


Biological replicates

Rich media
Rich media + SDS 0.05%
SA
REC-1
REC-2
SA
REC-1
REC-2

Rich media
Rich media + Calcoflour 10 µg/mL
SA
REC-1
REC-2
SA
REC-1
REC-2

Rich media + Congo red 50 µg/mL
SA
REC-1
REC-2
SA
REC-1
REC-2

SA = Sensitive ancestor (YMH026)
REC-1 = Resistant evolved clone 1 (YMH027)
REC-2 = Resistant evolved clone 2 (YMH032)

Rich media
Rich media + Fluconazole 20 µg/mL
SA
REC-1
REC-2
SA
REC-1
REC-2

Rich media
Rich media + 1.5M KCl
SA
REC-1
REC-2
SA
REC-1
REC-2

Rich media + 1.5M NaCl
SA
REC-1
REC-2
SA
REC-1
REC-2
