## Supplemental Figure S5 for "Collateral sensitivity associated with adaptive resistance to killer yeast toxin"

### Allele frequency of mutant *SSK1* and corresponding toxin phenotype data

**A** *SSK1* mutant allele frequency

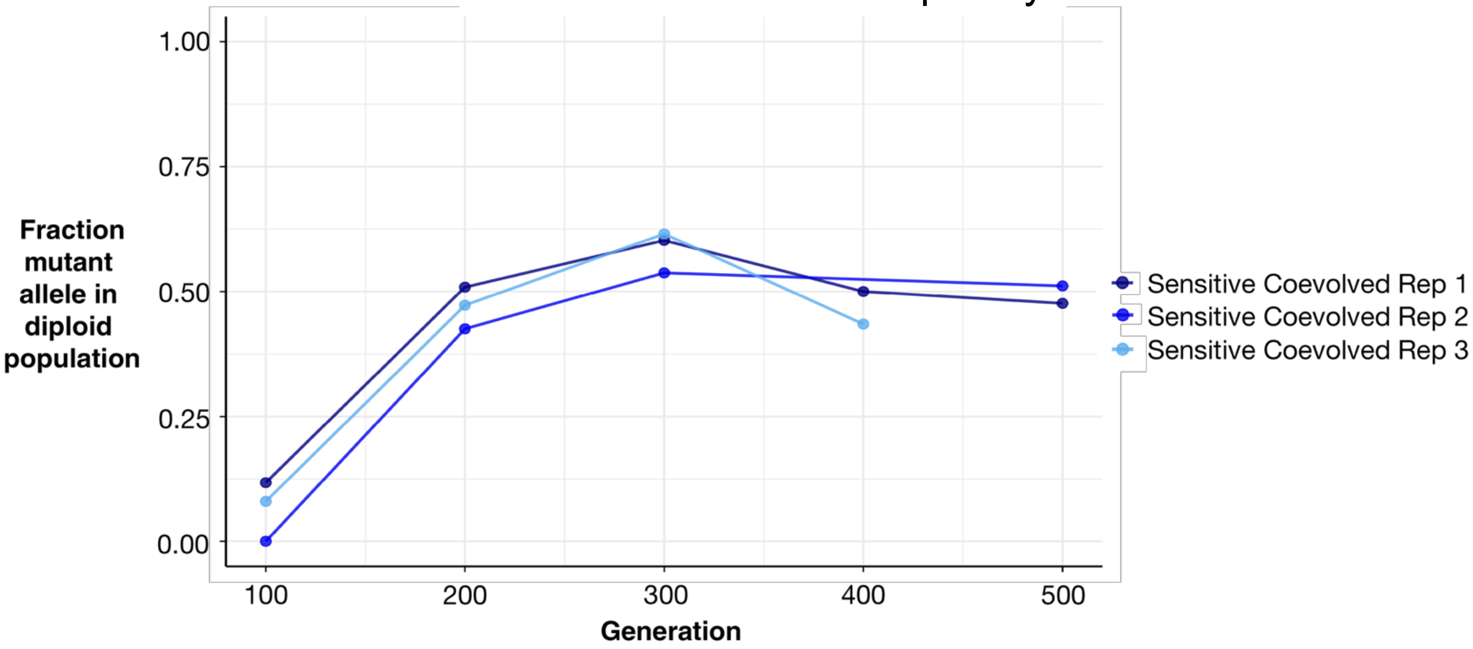


**B** Population toxin sensitivity

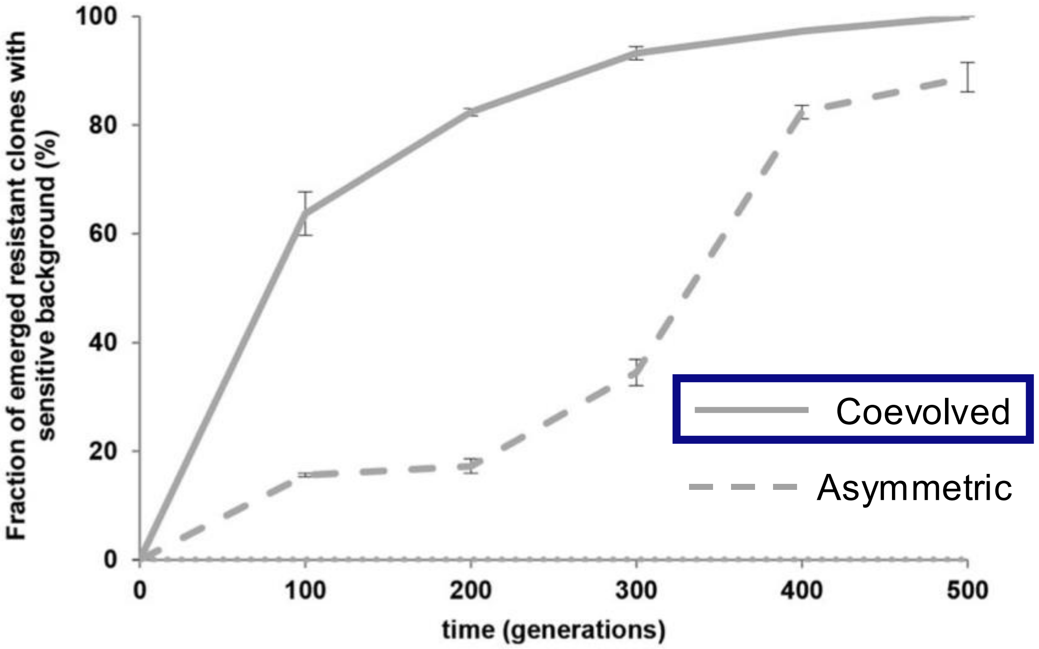
