## Supplemental Table S2 for "Collateral sensitivity associated with adaptive resistance to killer yeast toxin"

| Treatment comparison | GOID | TERM | CORRECTED_PVALUE |
| --- | --- | --- | --- |
| RichMedia_20-minute | GO:0005618 | cell wall | 3.32E-06 |
| RichMedia_20-minute | GO:0009277 | fungal-type cell wall | 3.32E-06 |
| RichMedia_20-minute | GO:0030312 | external encapsulating structure | 3.32E-06 |
| RichMedia_20-minute | GO:0071944 | cell periphery | 0.00052092 |
| RichMedia_20-minute | GO:0005199 | structural constituent of cell wall | 3.23E-07 |
| RichMedia_20-minute | GO:0003993 | acid phosphatase activity | 7.14E-06 |
| RichMedia_20-minute | GO:0031505 | fungal-type cell wall organization | 0.000903694 |
| RichMedia_20-minute | GO:0045229 | external encapsulating structure orga[illegible] | 0.000934661 |
| RichMedia_20-minute | GO:0071555 | cell wall organization | 0.000934661 |
| RichMedia_20-minute | GO:0071852 | fungal-type cell wall organization or bi[illegible] | 0.001647986 |
| RichMedia_20-minute | GO:0071554 | cell wall organization or biogenesis | 0.002449531 |
| RichMedia_2-hour | GO:0005618 | cell wall | 3.08E-07 |
| RichMedia_2-hour | GO:0009277 | fungal-type cell wall | 3.08E-07 |
| RichMedia_2-hour | GO:0030312 | external encapsulating structure | 3.08E-07 |
| RichMedia_2-hour | GO:0071944 | cell periphery | 0.000327357 |
| RichMedia_2-hour | GO:0000322 | storage vacuole | 0.00596842 |
| RichMedia_2-hour | GO:0000323 | lytic vacuole | 0.00596842 |
| RichMedia_2-hour | GO:0000324 | fungal-type vacuole | 0.00596842 |
| RichMedia_2-hour | GO:0005773 | vacuole | 0.009058929 |
| RichMedia_2-hour | GO:0005199 | structural constituent of cell wall | 3.39E-09 |
| RichMedia_2-hour | GO:0003993 | acid phosphatase activity | 1.40E-05 |
| RichMedia_2-hour | GO:0031505 | fungal-type cell wall organization | 8.48E-05 |
| RichMedia_2-hour | GO:0045229 | external encapsulating structure orga[illegible] | 8.83E-05 |
| RichMedia_2-hour | GO:0071555 | cell wall organization | 8.83E-05 |
| RichMedia_2-hour | GO:0071852 | fungal-type cell wall organization or bi[illegible] | 0.000174878 |
| RichMedia_2-hour | GO:0071554 | cell wall organization or biogenesis | 0.000281955 |
| CongoRed_20-minute | GO:0005618 | cell wall | 4.28E-05 |
| CongoRed_20-minute | GO:0009277 | fungal-type cell wall | 4.28E-05 |
| CongoRed_20-minute | GO:0030312 | external encapsulating structure | 4.28E-05 |
| CongoRed_20-minute | GO:0071944 | cell periphery | 0.000964974 |
| CongoRed_20-minute | GO:0000322 | storage vacuole | 0.005580071 |
| CongoRed_20-minute | GO:0000323 | lytic vacuole | 0.005580071 |
| CongoRed_20-minute | GO:0000324 | fungal-type vacuole | 0.005580071 |
| CongoRed_20-minute | GO:0005773 | vacuole | 0.008072519 |
| CongoRed_20-minute | GO:0003993 | acid phosphatase activity | 3.82E-06 |
| CongoRed_20-minute | GO:0005199 | structural constituent of cell wall | 3.09E-05 |
| CongoRed_20-minute | GO:0016791 | phosphatase activity | 0.000740992 |

| | | | |
|---|---|---|---|
| CongoRed_20-minute | GO:0042578 | phosphoric ester hydrolase activity | 0.001144848 |
| CongoRed_20-minute | GO:0031505 | fungal-type cell wall organization | 0.008036463 |
| CongoRed_20-minute | GO:0045229 | external encapsulating structure orga | 0.008254906 |
| CongoRed_20-minute | GO:0071555 | cell wall organization | 0.008254906 |
| CongoRed_2-hour | GO:0005576 | extracellular region | 0.002287079 |
| CongoRed_2-hour | GO:0003993 | acid phosphatase activity | 2.86E-06 |
| CongoRed_2-hour | GO:0016791 | phosphatase activity | 0.000555744 |
| CongoRed_2-hour | GO:0042578 | phosphoric ester hydrolase activity | 0.000858636 |
| SDS_20-minute | GO:0005199 | structural constituent of cell wall | 4.38E-05 |
| SDS_20-minute | GO:0003993 | acid phosphatase activity | 0.001546644 |
| SDS_2-hour | GO:0005618 | cell wall | 1.80E-06 |
| SDS_2-hour | GO:0009277 | fungal-type cell wall | 1.80E-06 |
| SDS_2-hour | GO:0030312 | external encapsulating structure | 1.80E-06 |
| SDS_2-hour | GO:0071944 | cell periphery | 0.001707917 |
| SDS_2-hour | GO:0000322 | storage vacuole | 0.002574118 |
| SDS_2-hour | GO:0000323 | lytic vacuole | 0.002574118 |
| SDS_2-hour | GO:0000324 | fungal-type vacuole | 0.002574118 |
| SDS_2-hour | GO:0005773 | vacuole | 0.003547574 |
| SDS_2-hour | GO:0005618 | cell wall | 1.80E-06 |
| SDS_2-hour | GO:0009277 | fungal-type cell wall | 1.80E-06 |
| SDS_2-hour | GO:0030312 | external encapsulating structure | 1.80E-06 |
| SDS_2-hour | GO:0071944 | cell periphery | 0.001707917 |
| SDS_2-hour | GO:0000322 | storage vacuole | 0.002574118 |
| SDS_2-hour | GO:0000323 | lytic vacuole | 0.002574118 |
| SDS_2-hour | GO:0000324 | fungal-type vacuole | 0.002574118 |
| SDS_2-hour | GO:0005773 | vacuole | 0.003547574 |
| SDS_2-hour | GO:0015891 | siderophore transport | 0.000879507 |
| SDS_2-hour | GO:1901678 | iron coordination entity transport | 0.004770216 |

| UNCORRECTED_PVALUE | NUM_LIST_ANNOTATIONS | LIST_SIZE | TOTAL_NUM_ANNOTATIONS | POPULATION_SIZE | FDR_RATE |
| --- | --- | --- | --- | --- | --- |
| 1.58E-07 | 6 | 19 | 101 | 7166 | 0.00% |
| 1.58E-07 | 6 | 19 | 101 | 7166 | 0.00% |
| 1.58E-07 | 6 | 19 | 101 | 7166 | 0.00% |
| 2.48E-05 | 9 | 19 | 687 | 7166 | 0.00% |
| 2.49E-08 | 4 | 19 | 13 | 7166 | 0.00% |
| 5.50E-07 | 3 | 19 | 7 | 7166 | 0.00% |
| 2.74E-05 | 5 | 19 | 143 | 7166 | 0.00% |
| 2.83E-05 | 5 | 19 | 144 | 7166 | 0.00% |
| 2.83E-05 | 5 | 19 | 144 | 7166 | 0.00% |
| 4.99E-05 | 5 | 19 | 162 | 7166 | 1.00% |
| 7.42E-05 | 5 | 19 | 176 | 7166 | 0.80% |
| 1.28E-08 | 7 | 22 | 101 | 7166 | 0.00% |
| 1.28E-08 | 7 | 22 | 101 | 7166 | 0.00% |
| 1.28E-08 | 7 | 22 | 101 | 7166 | 0.00% |
| 1.36E-05 | 10 | 22 | 687 | 7166 | 0.00% |
| 0.000248684 | 7 | 22 | 443 | 7166 | 1.60% |
| 0.000248684 | 7 | 22 | 443 | 7166 | 1.33% |
| 0.000248684 | 7 | 22 | 443 | 7166 | 1.14% |
| 0.000377455 | 7 | 22 | 474 | 7166 | 1.50% |
| 2.12E-10 | 5 | 22 | 13 | 7166 | 0.00% |
| 8.72E-07 | 3 | 22 | 7 | 7166 | 0.00% |
| 3.26E-06 | 6 | 22 | 143 | 7166 | 0.00% |
| 3.40E-06 | 6 | 22 | 144 | 7166 | 0.00% |
| 3.40E-06 | 6 | 22 | 144 | 7166 | 0.00% |
| 6.73E-06 | 6 | 22 | 162 | 7166 | 0.00% |
| 1.08E-05 | 6 | 22 | 176 | 7166 | 0.00% |
| 1.94E-06 | 5 | 16 | 101 | 7166 | 0.00% |
| 1.94E-06 | 5 | 16 | 101 | 7166 | 0.00% |
| 1.94E-06 | 5 | 16 | 101 | 7166 | 0.00% |
| 4.39E-05 | 8 | 16 | 687 | 7166 | 0.00% |
| 0.00025364 | 6 | 16 | 443 | 7166 | 2.40% |
| 0.00025364 | 6 | 16 | 443 | 7166 | 2.00% |
| 0.00025364 | 6 | 16 | 443 | 7166 | 1.71% |
| 0.000366933 | 6 | 16 | 474 | 7166 | 3.00% |
| 3.18E-07 | 3 | 16 | 7 | 7166 | 0.00% |
| 2.58E-06 | 3 | 16 | 13 | 7166 | 0.00% |
| 6.17E-05 | 4 | 16 | 102 | 7166 | 0.67% |

| | | | | | |
|---|---|---|---|---|---|
| 9.54E-05 | 4 | 16 | 114 | 7166 | 0.50% |
| 0.000229613 | 4 | 16 | 143 | 7166 | 34.00% |
| 0.000235854 | 4 | 16 | 144 | 7166 | 17.00% |
| 0.000235854 | 4 | 16 | 144 | 7166 | 11.33% |
| 9.94E-05 | 3 | 16 | 42 | 7166 | 0.00% |
| 3.18E-07 | 3 | 16 | 7 | 7166 | 0.00% |
| 6.17E-05 | 4 | 16 | 102 | 7166 | 3.00% |
| 9.54E-05 | 4 | 16 | 114 | 7166 | 2.67% |
| 3.13E-06 | 3 | 17 | 13 | 7166 | 0.00% |
| 0.000110475 | 2 | 17 | 7 | 7166 | 1.00% |
| 1.20E-07 | 5 | 10 | 101 | 7166 | 0.00% |
| 1.20E-07 | 5 | 10 | 101 | 7166 | 0.00% |
| 1.20E-07 | 5 | 10 | 101 | 7166 | 0.00% |
| 0.000113861 | 6 | 10 | 687 | 7166 | 0.00% |
| 0.000171608 | 5 | 10 | 443 | 7166 | 0.00% |
| 0.000171608 | 5 | 10 | 443 | 7166 | 0.00% |
| 0.000171608 | 5 | 10 | 443 | 7166 | 0.00% |
| 0.000236505 | 5 | 10 | 474 | 7166 | 0.25% |
| 1.20E-07 | 5 | 10 | 101 | 7166 | 0.00% |
| 1.20E-07 | 5 | 10 | 101 | 7166 | 0.00% |
| 1.20E-07 | 5 | 10 | 101 | 7166 | 0.00% |
| 0.000113861 | 6 | 10 | 687 | 7166 | 0.00% |
| 0.000171608 | 5 | 10 | 443 | 7166 | 0.00% |
| 0.000171608 | 5 | 10 | 443 | 7166 | 0.00% |
| 0.000171608 | 5 | 10 | 443 | 7166 | 0.00% |
| 0.000236505 | 5 | 10 | 474 | 7166 | 0.25% |
| 4.89E-05 | 2 | 10 | 8 | 7166 | 16.00% |
| 0.000265012 | 2 | 10 | 18 | 7166 | 18.00% |

| EXPECTED_FALSE_POSITIVES |
| ---: |
| 0 |
| 0 |
| 0 |
| 0 |
| 0 |
| 0 |
| 0 |
| 0 |
| 0 |
| 0.04 |
| 0.04 |
| 0 |
| 0 |
| 0 |
| 0 |
| 0.08 |
| 0.08 |
| 0.08 |
| 0.12 |
| 0 |
| 0 |
| 0 |
| 0 |
| 0 |
| 0 |
| 0 |
| 0 |
| 0 |
| 0 |
| 0 |
| 0.12 |
| 0.12 |
| 0.12 |
| 0.24 |
| 0 |
| 0 |
| 0.02 |

| |
|---|
| 0.02 |
| 0.34 |
| 0.34 |
| 0.34 |
| 0 |
| 0 |
| 0.06 |
| 0.08 |
| 0 |
| 0.02 |
| 0 |
| 0 |
| 0 |
| 0 |
| 0 |
| 0 |
| 0 |
| 0.02 |
| 0 |
| 0 |
| 0 |
| 0 |
| 0 |
| 0 |
| 0 |
| 0.02 |
| 0.16 |
| 0.36 |

| ANNOTATED_GENES |
| --- |
| YKL163W, YKL096W, YLR042C, YDR077W, YKL096W-A, YBR093C |
| YKL163W, YLR042C, YKL096W, YDR077W, YKL096W-A, YBR093C |
| YBR093C, YKL096W-A, YDR077W, YLR042C, YKL096W, YKL163W |
| YKL163W, YOL122C, YLR121C, YAR071W, YDR077W, YKL096W, YLR042C, YBR093C, YKL096W-A |
| YKL096W, YKL096W-A, YDR077W, YKL163W |
| YAR071W, YHR215W, YBR093C |
| YDR077W, YLR121C, YKL163W, YKL096W, YKL096W-A |
| YKL096W-A, YKL096W, YKL163W, YLR121C, YDR077W |
| YKL163W, YKL096W, YKL096W-A, YDR077W, YLR121C |
| YDR077W, YLR121C, YKL163W, YKL096W, YKL096W-A |
| YDR077W, YLR121C, YKL163W, YKL096W, YKL096W-A |
| YKL163W, YDR077W, YBR093C, YLR194C, YLR042C, YKL096W, YKL096W-A |
| YKL096W, YKL096W-A, YLR042C, YLR194C, YDR077W, YBR093C, YKL163W |
| YLR194C, YLR042C, YKL163W, YDR077W, YBR093C, YKL096W-A, YKL096W |
| YBR093C, YAR071W, YDR077W, YKL163W, YLR042C, YLR194C, YLR121C, YOL122C, YKL096W, YKL096W-A |
| YKR013W, YLR194C, YHR215W, YKL096W, YLR042C, YJL116C, YOL122C |
| YLR042C, YKR013W, YLR194C, YHR215W, YKL096W, YOL122C, YJL116C |
| YLR042C, YKL096W, YLR194C, YKR013W, YHR215W, YOL122C, YJL116C |
| YKL096W, YHR215W, YLR194C, YKR013W, YLR042C, YJL116C, YOL122C |
| YKL163W, YDR077W, YKL096W, YLR194C, YKL096W-A |
| YAR071W, YHR215W, YBR093C |
| YKL163W, YKL096W-A, YKL096W, YLR194C, YDR077W, YLR121C |
| YKL096W-A, YKL163W, YLR194C, YKL096W, YLR121C, YDR077W |
| YKL096W-A, YKL163W, YLR194C, YKL096W, YLR121C, YDR077W |
| YKL096W-A, YKL163W, YLR121C, YDR077W, YLR194C, YKL096W |
| YKL163W, YKL096W-A, YDR077W, YLR121C, YKL096W, YLR194C |
| YLR194C, YKL096W, YLR042C, YBR093C, YKL096W-A |
| YKL096W-A, YBR093C, YKL096W, YLR194C, YLR042C |
| YBR093C, YKL096W-A, YLR042C, YLR194C, YKL096W |
| YBR093C, YKL096W-A, YKL096W, YLR121C, YOL122C, YAR071W, YLR042C, YLR194C |
| YOL052C-A, YLR194C, YLR042C, YKL096W, YHR215W, YOL122C |
| YKL096W, YLR194C, YOL052C-A, YHR215W, YLR042C, YOL122C |
| YOL122C, YLR194C, YLR042C, YOL052C-A, YKL096W, YHR215W |
| YOL122C, YLR194C, YKL096W, YOL052C-A, YHR215W, YLR042C |
| YBR093C, YAR071W, YHR215W |
| YLR194C, YKL096W, YKL096W-A |
| YBR093C, YAR071W, YHR215W, YKR053C |

| |
|---|
| YBR093C, YAR071W, YHR215W, YKR053C |
| YLR121C, YKL096W-A, YKL096W, YLR194C |
| YLR121C, YKL096W, YLR194C, YKL096W-A |
| YLR121C, YKL096W-A, YKL096W, YLR194C |
| YDR461W, YKR013W, YAR071W |
| YAR071W, YBR093C, YHR215W |
| YBR093C, YHR215W, YAR071W, YER062C |
| YBR093C, YHR215W, YAR071W, YER062C |
| YKL163W, YKL096W, YKL096W-A |
| YHR215W, YAR071W |
| YKL163W, YLR042C, YBR093C, YOR382W, YOR383C |
| YKL163W, YLR042C, YOR382W, YBR093C, YOR383C |
| YLR042C, YKL163W, YOR383C, YOR382W, YBR093C |
| YOR383C, YAR071W, YKL163W, YOR382W, YBR093C, YLR042C |
| YOR383C, YOR382W, YHR215W, YJL116C, YLR042C |
| YJL116C, YOR382W, YHR215W, YOR383C, YLR042C |
| YLR042C, YOR383C, YJL116C, YHR215W, YOR382W |
| YJL116C, YOR382W, YHR215W, YOR383C, YLR042C |
| YKL163W, YLR042C, YBR093C, YOR382W, YOR383C |
| YKL163W, YLR042C, YOR382W, YBR093C, YOR383C |
| YLR042C, YKL163W, YOR383C, YOR382W, YBR093C |
| YOR383C, YAR071W, YKL163W, YOR382W, YBR093C, YLR042C |
| YOR383C, YOR382W, YHR215W, YJL116C, YLR042C |
| YJL116C, YOR382W, YHR215W, YOR383C, YLR042C |
| YLR042C, YOR383C, YJL116C, YHR215W, YOR382W |
| YJL116C, YOR382W, YHR215W, YOR383C, YLR042C |
| YOR382W, YOR383C |
| YOR382W, YOR383C |
